# An intermediate conformational landscape links active and repressive states of PPARγ

**DOI:** 10.64898/2026.12.08.771963

**Authors:** Mithun Nag Karadi Giridhar, Julian Rosenberg, Alexander D. Hondros, Charlotte A. Miller, Brian MacTavish, Jinsai Shang, Di Zhu, Patrick R. Griffin, Theodore M. Kamenecka, Douglas J. Kojetin

## Abstract

Nuclear receptors regulate transcription through ligand-dependent shifts between active and repressive states, yet how these states interconvert and expose buried orthosteric pockets remains unclear. We mapped the intermediate landscape of the apo peroxisome proliferator-activated receptor gamma (PPARγ) ligand-binding domain (LBD) using folding experiments, NMR spectroscopy, and atomistic simulations. A stable LBD core anchors a dynamic orthosteric pocket that partially unfolds, enabling helix 12 rearrangement and exposing the pocket to solvent. Simulated intermediates bridge the solvent-exposed active and pocket-inserted repressive helix 12 conformations observed crystallographically and previously shown by NMR to exchange in apo PPARγ. Deep-learning ensembles sampled gating-like and partially unfolded conformations resembling those observed in the simulations. Chemical crosslinks support structural features of the simulated intermediates. We propose a gating mechanism in which transient pocket exposure couples ligand access to conformational exchange between active and repressive LBD states.

## MAIN TEXT

Nuclear receptors (NRs) are a superfamily of transcription factors that translate metabolic signals into changes in gene expression through an evolutionarily conserved ligand-binding domain (LBD) (*1*). Agonist binding to a solvent-occluded orthosteric pocket stabilizes the C-terminal helix 12 in a solvent-exposed active conformation, nucleating the activation function-2 (AF-2) surface to recruit coactivators (*2–4*). Crystal structures of apo NR LBDs usually resolve in an “active-like” conformation stabilized by lattice contacts. However, unliganded (apo) NR LBDs are dynamic conformational ensembles in solution (*5*, *6*). The structures of the intermediates in the native apo NR LBD ensemble remain unresolved. Resolving these intermediates could clarify how ligands access buried orthosteric pockets and how pharmacologically distinct compounds modulate NR activity.

Peroxisome proliferator-activated receptor gamma (PPARγ) is a well-characterized system for studying the apo LBD conformational ensemble, with extensive crystallographic, nuclear magnetic resonance (NMR) spectroscopy, hydrogen/deuterium exchange mass spectrometry (HDX-MS), and chemical crosslinking mass spectrometry (XL-MS) data providing complementary insights into its structure and dynamics. Crystal structures show that orthosteric PPARγ agonists stabilize helix 12 in a solvent-exposed active conformation for coactivator binding (*7*, *8*), orthosteric antagonists and inverse agonists dislodge helix 12 into nonproductive solvent-exposed states (*9*, *10*), and covalent inverse agonists trap helix 12 within the orthosteric pocket, exposing an expanded corepressor-binding surface that enables high-affinity corepressor binding (*11*, *12*). NMR studies revealed that a covalent ligand series with graded efficacies spanning inverse agonism, antagonism, and partial agonism tunes transcription by shifting the LBD conformational ensemble between active and repressive states that are natively populated in the absence of ligand (*13*).

Crystal structures of apo PPARγ LBD capture “active” and “inactive” helix 12 conformations stabilized by lattice contacts (*7*) (**fig. S1**). However, HDX-MS reveals high solvent accessibility of the apo orthosteric pocket and helix 12 (*14–16*), while NMR detects microsecond-to-millisecond conformational exchange between two or more conformations (*17*, *18*). Our previous paramagnetic relaxation enhancement (PRE) NMR studies showed that apo helix 12 samples both solvent-exposed active-like and solvent-occluded, pocket-inserted repressive-like conformations in the absence of ligand (*11*, *19*). XL-MS provided complementary distance restraints that were previously modeled by allowing helix 12 to move relative to an otherwise active-like LBD scaffold (*20*), implicating alternative helix 12 conformations without resolving the broader intermediate landscape. Taken together, these findings indicate that the available apo crystal structures capture only part of the conformational ensemble sampled in solution. How the apo PPARγ LBD transitions between active and repressive states, and which intermediate conformations enable helix 12 rearrangement and pocket exposure, remain unresolved. Here, we integrate NMR and protein folding studies with enhanced-sampling simulations and deep-learning ensemble prediction to define the intermediate landscape connecting active and repressive states of the apo PPARγ LBD.

### An intrinsic landscape of conformational exchange and folding intermediates in apo PPARγ

Previous NMR chemical shift perturbation (CSP) studies linked colinear shifts of AF-2 residue G399 to graded coregulator recruitment, transcription, and gene expression, with the apo peak shifted toward the repressive endpoint (*8*, *13*). To probe orthosteric pocket dynamics, we monitored G258 on helix 2′ near the orthosteric pocket β-sheet (**Fig. 1A**). G258 lies close to bound ligands and the pocket-inserted helix 12 in the repressive conformation but does not directly contact either, making it a sensitive reporter of local pocket conformation.

**Fig. 1.**
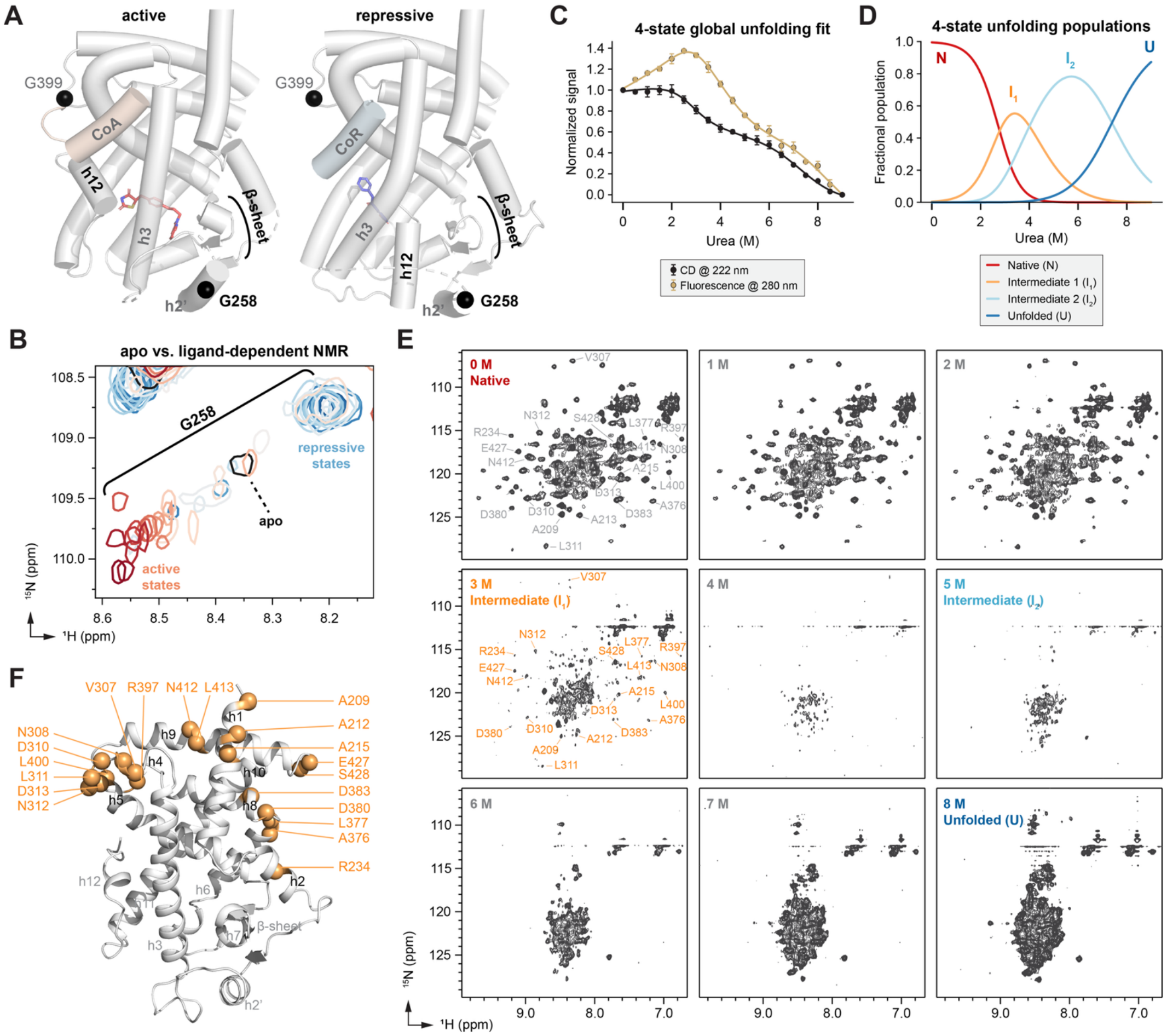
Active–repressive exchange and multistate unfolding of apo PPARγ LBD. (**A**) Structural location of G258 and G399 in the active (PDB 6ONJ; left) and repressive (PDB 6ONI; right) PPARγ LBD crystal structures, bound to rosiglitazone/MED1 and T0070907/NCoR1, respectively. (**B**) Overlay of the G258 region of 2D [¹H,¹⁵N]-TROSY-HSQC spectra of ¹⁵N-labeled PPARγ LBD under 40 conditions comprising apo protein and protein bound to ligands, coregulator peptides, or their combinations (**table S1**). The G258 resonance shifts between active and repressive conformations. (**C**) Global fit of urea-induced unfolding of the apo PPARγ LBD to a four-state model using far-UV circular dichroism (CD) at 222 nm (n = 4) and intrinsic tyrosine fluorescence (excitation at 280 nm; n = 6; mean ± s.d.). (**D**) Fractional populations of the four species calculated from the global fit in (**C**). (**E**) 2D [^1^H,^15^N]-TROSY-HSQC NMR spectra of ^15^N-labeled apo-PPARγ LBD acquired with increasing urea concentrations track separate separate intermediate peak the structural transition from a folded ensemble (0–2 M) through partially unfolded heterogeneous intermediates (3–5 M) to a dynamically unfolded state (6–8 M). Annotations identify the folding species in (**D**) enriched at the indicated urea concentrations. (**F**) Residues with dispersed NMR peaks still detectable at 3 M urea, where the global fit favors I_1_, mapped onto the PPARγ LBD (PDB 1PRG).

We analyzed 2D [^1^H,^15^N]-TROSY-HSQC spectra of ^15^N-labeled PPARγ LBD across 40 conditions spanning apo, noncovalent orthosteric ligands (agonists, antagonists, and inverse agonists), covalent ligands (partial agonists, antagonists, and inverse agonists), and coactivator/corepressor peptides (**Fig. 1B, table S1, and fig. S2**). Repressive state G258 peaks clustered upfield and active peaks clustered downfield along a colinear CSP trajectory. Like G399, the apo G258 peak falls between these clusters, closer to the repressive cluster, consistent with population-averaged active-repressive exchange and a greater repressive-like contribution under these conditions. However, the CSP trajectory does not distinguish exchange between endpoint-like conformations from exchange involving additional intermediates, nor does it establish a discrete intermediate structure or kinetic pathway.

To characterize the apo LBD folding landscape, we monitored urea denaturation by far-UV circular dichroism (CD) and intrinsic tyrosine fluorescence (**fig. S3, A and B**). An initial redshift in average emission wavelength up to 2.5 M urea occurred without a detectable loss of helicity by CD, consistent with localized tertiary perturbations. A subsequent blueshift accompanied cooperative helical unfolding. Unfolding was reproducible, whereas refolding exhibited concentration-dependent hysteresis associated with aggregation. Time-resolved fluorescence resonance energy transfer (TR-FRET) showed refolding yields only a partial recovery of ligand-dependent coactivator peptide binding, and atomic force microscopy (AFM) showed aggregates after refolding by dialysis (**fig. S3, C and D, and figs. S4 and S5**), suggesting that aggregation competes with productive refolding. Global fitting of the CD and fluorescence unfolding data favored a four-state model with two folding intermediates, I_1_ and I_2_ (**Fig. 1, C and D, fig. S6, and table S2**), extending earlier analyses that fitted CD and fluorescence separately to two- and three-state models, respectively (*21*).

Differential scanning fluorimetry (DSF) revealed high initial dye fluorescence that decreased upon heating, consistent with exposed hydrophobic regions in the apo ensemble (**fig. S7**). The fitted unfolding populations shifted sharply from the native state toward I_1_ under mild denaturing conditions (**Fig. 1D**), consistent with susceptibility to partial unfolding.

NMR spectra of ^15^N-labeled PPARγ LBD retained chemical shift dispersion up to 2 M urea, followed by extensive peak broadening at 3–5 M and the reappearance of poorly dispersed peaks at higher urea concentrations (**Fig. 1E**). During the transition from the native to the I_1_ state, NMR peak intensities decreased, with residual dispersed peaks at 3 M urea mapping primarily to residues within and near helices 1, 4, 5, 8, and 9 (**Fig. 1, E and F**), suggesting that these regions form a relatively stable structural folding core. Together, these observations support a multistate unfolding model with partially unfolded intermediates and suggest that mild denaturing conditions perturb local tertiary structure in the apo LBD before substantial loss of helical secondary structure.

### A stable structural core anchors a dynamic orthosteric pocket

To determine whether a similar pattern of partial unfolding emerged at atomistic resolution, we performed conventional 1-µs all-atom MD (cMD) simulations in water and 8 M urea initiated from models derived from three crystal structures: apo active-like (PDB 3PRG) (*22*), active with solvent-exposed helix 12 (PDB 6ONJ) (*11*), and repressive with pocket-inserted helix 12 (PDB 6ONI) (*11*), with ligands and coregulator peptides removed from the latter two. Compared with the water controls, simulations in 8 M urea showed time-dependent increases in radius of gyration (**fig. S8**) and sampled partially unfolded conformations (**Fig. 2A**) at 100 ns before more extensive unfolding later in the trajectories. The partially unfolded conformations exhibited increased solvent exposure of the orthosteric pocket and structural rearrangements involving helices 3, 11, and 12 while retaining a relatively stable structural core that includes helices 1, 4, 5, 8, 9, and 10, overlapping the more stable regions of the LBD mapped by NMR at 3 M urea (**Fig. 1F**).

**Fig. 2.**
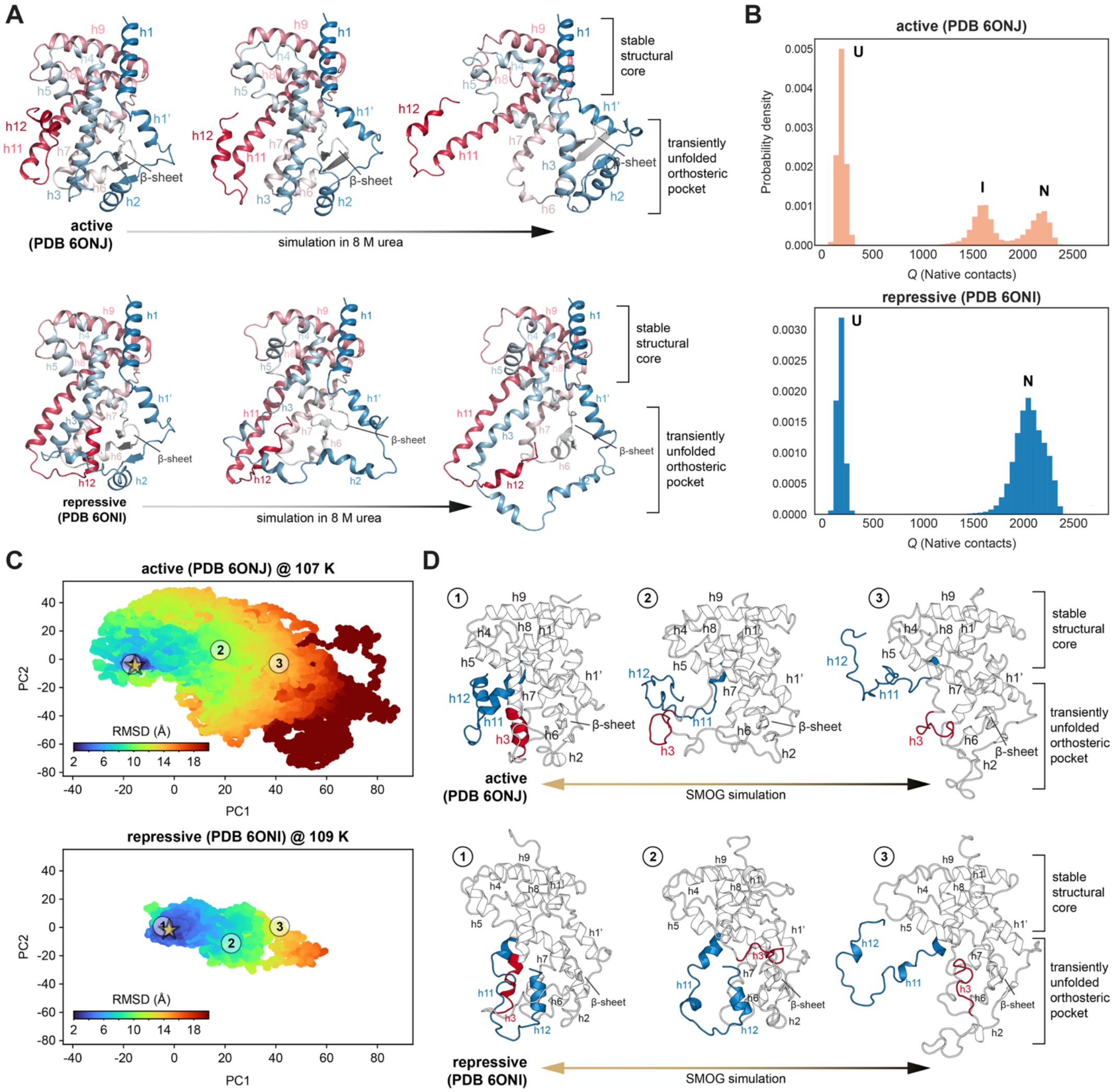
Urea and SMOG simulations reveal a shared pattern of partial unfolding in apo PPARγ LBD. (**A**) Representative conformations sampled during conventional 1-µs all-atom MD simulations in 8 M urea, arranged from left to right with increasing simulation time and colored from the N terminus (blue) to the C terminus (red). (**B**) Probability distributions of the number of native contacts (*Q*) in the 6ONJ- and 6ONI-derived SMOG simulations. Labels denote native (N), intermediate (I), and unfolded (U) populations; a separate intermediate peak is resolved only for the active-state model. (**C**) PCA projections of representative all-atom structure-based SMOG T-REMD trajectories, colored by RMSD (Å) relative to the corresponding starting structure. Stars mark starting structures; numbered regions identify (**D**) representative conformations showing partial unfolding involving helix 3 (red) and helices 11 and 12 (blue).

To further characterize the apo PPARγ LBD unfolding landscape, we performed SMOG (Structure-Based Models for Biomolecules) temperature replica-exchange MD (T-REMD) simulations using the same starting models. RMSD analysis indicated repeated sampling of intermediate-like conformations in the active-state models, whereas such sampling was more limited in the repressive-state model (**fig. S9**). Native-contact distributions resolved native, intermediate, and unfolded populations for the active-state models, whereas the repressive-state model exhibited a predominantly bimodal distribution with a broad high-contact population extending toward lower contact counts but no separate intermediate peak (**Fig. 2B**). Potential-energy distributions likewise showed more clearly separated intermediate-energy populations in the active-state models, whereas the repressive-state model showed greater overlap across the low-to-intermediate-energy range (**fig. S10**). Despite these differences, principal component analysis (PCA) of selected replicas (**Fig. 2C**), together with inspection of representative structures (**Fig. 2D**), revealed a shared pattern of partial unfolding involving helices 3, 11, and 12 while preserving the structural core observed in the urea simulations (**Fig. 2A**). Thus, the repressive-state model sampled partially unfolded conformations without a separately resolved intermediate population in the native-contact and potential-energy analyses, potentially reflecting overlap with native-like conformations in these projections.

Together, the unfolding experiments and simulations suggest a bipartite structural organization of the apo PPARγ LBD in which a stable structural core anchors a dynamic orthosteric pocket that can partially unfold. This structural organization is consistent with the elevated hydrogen–deuterium exchange (*14–16*) and NMR line broadening associated with microsecond-to-millisecond conformational exchange (*17*, *18*) previously observed in the apo pocket region and helix 12.

### A gating helix 12 conformation bridges active and repressive states

To examine how ligands and coregulators influence the active and repressive ensembles, we performed triplicate 1-µs conventional all-atom MD (cMD) simulations of apo, ligand-bound, peptide-bound, and holo (ligand + peptide) PPARγ LBD complexes. Principal component analysis (PCA) and kernel density estimation separated active and repressive basins along PC1 and resolved within-basin fluctuations along PC2 (**fig. S11**). Relative to apo, the holo complexes showed reduced PC1 variance. In the repressive state, covalent inverse agonist or corepressor peptide binding alone produced comparable restriction; in the active state, agonists constrained the ensemble more than coactivator peptides. However, no cMD trajectory crossed between basins during the 1-µs simulations (**Fig. 3A**), leaving the active–repressive exchange implicated by NMR-detected microsecond-to-millisecond dynamics unresolved (*17*, *18*). To expand sampling, we performed triplicate 1-µs accelerated MD (aMD) simulations from the final structures of the corresponding cMD trajectories. aMD increased conformational sampling along PC2 and, in apo simulations, shifted the active ensemble toward the repressive basin along PC1 (**fig. S11**). The aMD-sampled intermediate state retained a solvent-exposed helix 12, which moved across the LBD surface to adopt a gating conformation in a groove between helices 3 and 11, accompanied by helix 11 reorientation and C-terminal elongation (**Fig. 3B**).

**Fig. 3.**
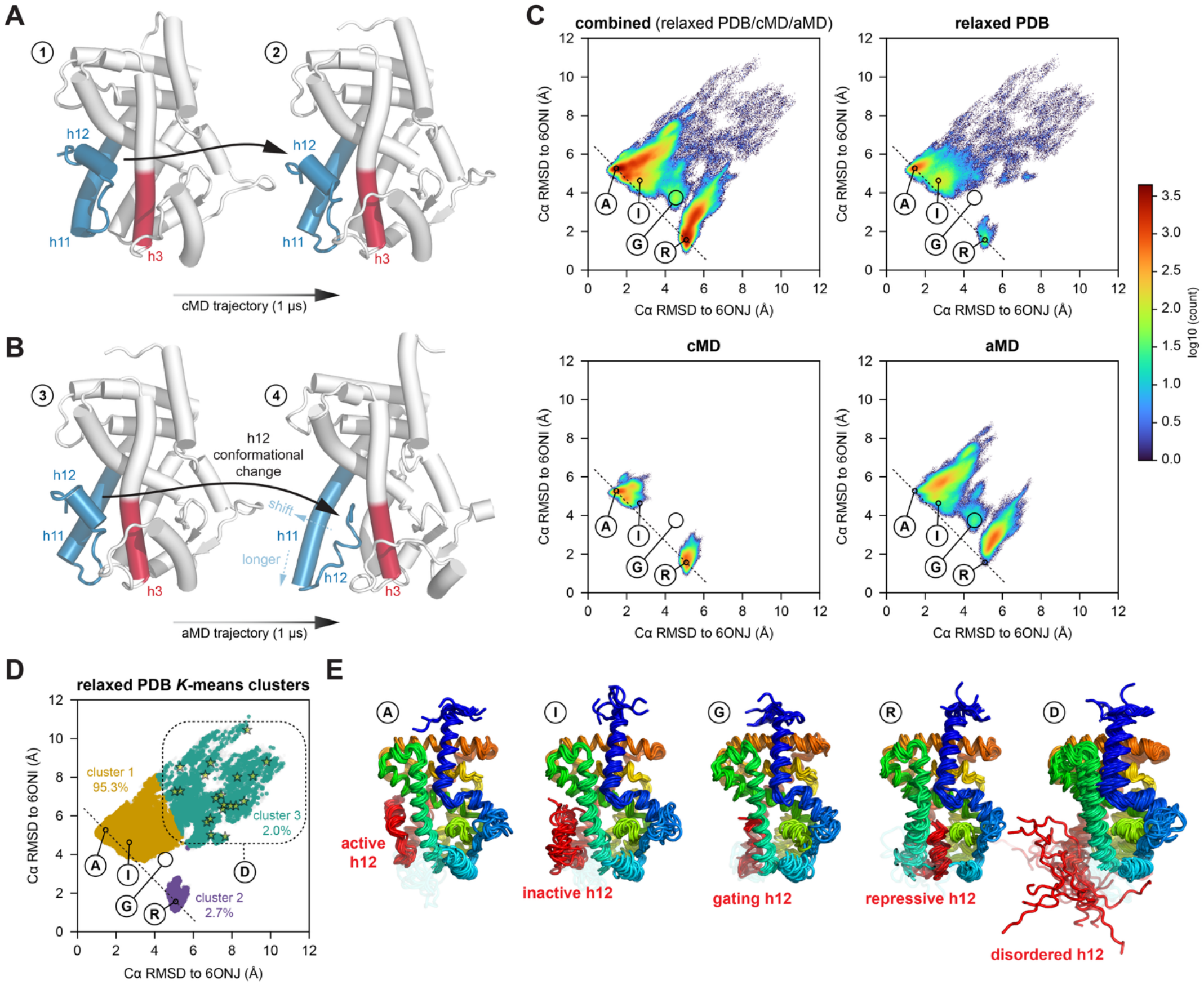
aMD reveals a surface-repositioned helix 12 gating state. (**A, B**) Starting (0 µs) and final (1 µs) conformations from representative cMD (**A**) and aMD (**B**) trajectories. Helices 11 and 12 are blue; helix 3 is red; and PCA landscape locations of structures 1–4 are shown in **fig. S11**. (**C**) Kernel density estimation (KDE) plots of relaxed PDB, cMD, and aMD ensembles, shown separately and combined, projected onto a shared coordinate space defined by Cα RMSD to active (PDB 6ONJ) and repressive (PDB 6ONI) reference conformations. (**D**) *K*-means clustering of the relaxed PDB ensemble identifies clusters containing active and inactive (cluster 1), repressive (cluster 2), or disordered (cluster 3) helix 12 conformations. Percentages indicate the fraction of conformations in each cluster. (**E**) Representative conformations overlaid from the designated regions in (**C**) and (**D**); helix 12 shown in red.

To compare the simulation landscapes with experimentally determined crystal structures, we analyzed 368 published PPARγ LBD crystal structures (620 unique chains; **data S1**). Regions lacking crystallographic electron density due to conformational disorder, including flexible loops and occasionally helix 12, were rebuilt *ab initio* as loops or disordered conformations, followed by energy minimization and 10-ns cMD relaxation. The relaxed crystal-derived structures were then projected alongside the cMD and aMD ensembles onto a global 2D-RMSD landscape referenced to crystallized active and repressive states (**Fig. 3C**). K-means clustering of this landscape (**Fig. 3D and data S2**) identified basins representing the active (A), inactive (I), repressive (R), and partially disordered helix 12 (D) conformations (**Fig. 3E**). The aMD-sampled gating basin (G) was absent from the relaxed crystal structures, whereas disordered helix 12 conformations extended further into the intervening landscape than the structured basins. The absence of the gating basin from the crystallographic ensemble motivated a broader exploration of the intermediate conformational landscape connecting active and repressive states.

### An intermediate gating landscape connects active and repressive states

To sample conformations beyond those accessed by cMD, aMD, and the relaxed PDB cMD, we performed 64-replica Hamiltonian replica-exchange MD (HREMD) simulations using the same active and repressive starting conformations (**figs. S12 to S14**). We recalculated PCA using the combined cMD and aMD trajectories with subsampled HREMD frames to prevent HREMD from dominating the principal components while retaining the main features of the cMD/aMD landscape. We then selected HREMD walkers that crossed between the active and repressive basins along PC1, excluding those confined to a single basin or sampling extensively unfolded conformations (**fig. S15**). On a global 2D-RMSD active-to-repressive state landscape, these filtered trajectories populated an expanded intermediate region overlapping the disordered helix 12 conformations in the relaxed crystal-derived ensemble (**Fig. 4A**). Time-lagged independent component analysis (TICA) of the filtered HREMD trajectories combined with cMD and aMD trajectories revealed a shared intermediate landscape connecting the active and repressive basins (**Fig. 4B and fig. S16A**).

**Fig. 4.**
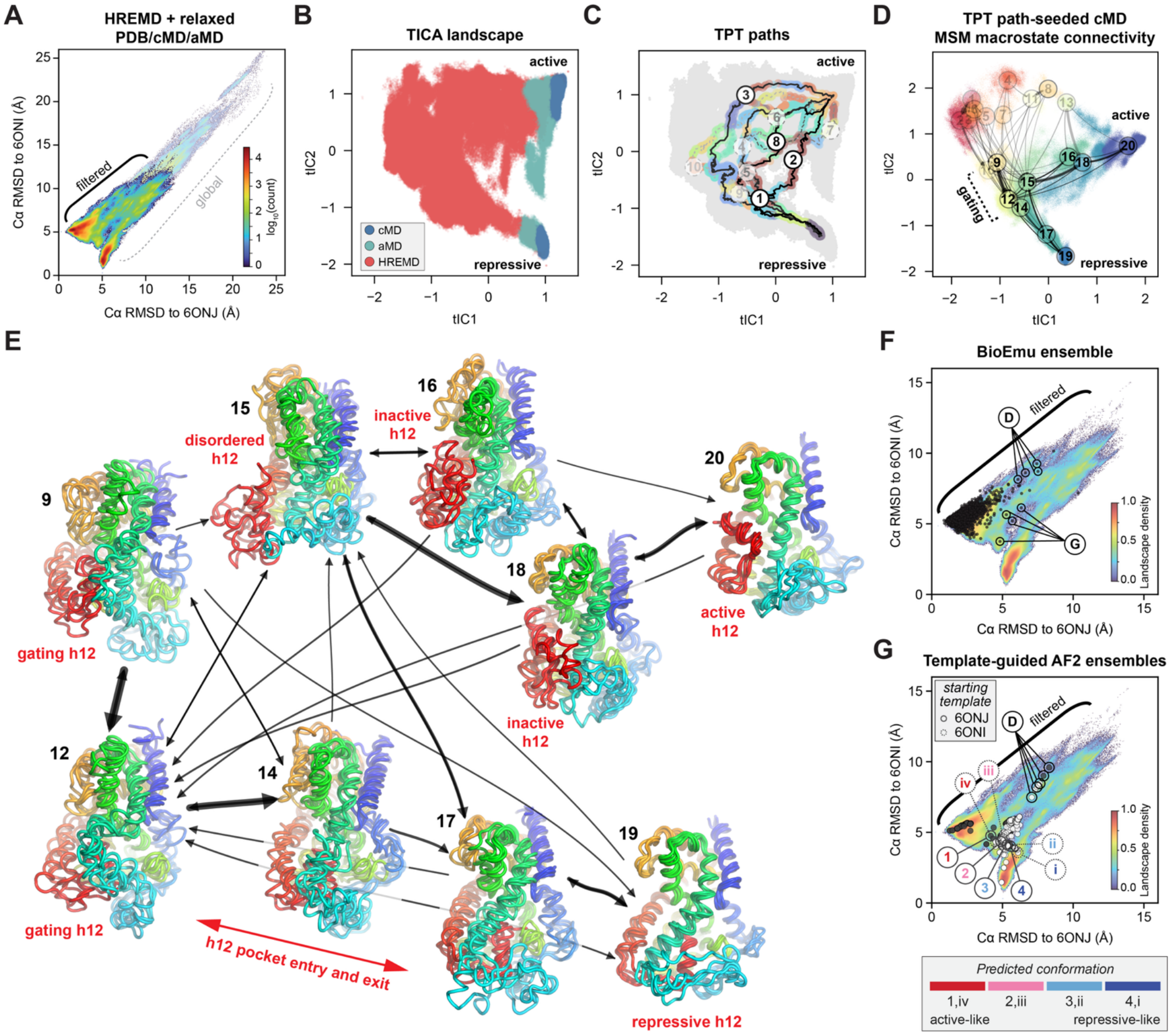
An intermediate conformational landscape links active and repressive PPARγ LBD states. (**A**) Global and filtered density plots of HREMD, relaxed PDB, cMD, and aMD trajectories projected by Cα RMSD to the active (PDB 6ONJ) and repressive (PDB 6ONI) conformations. (**B**) Contributions of cMD, aMD, and filtered hREMD simulations to the global TICA landscape. (**C**) Ten highest-flux exploratory TPT pathways from the combined trajectories. Black traces indicate paths 1–3 and 8 selected for pathway-seeded unbiased cMD. (**D**) TICA landscape of the pathway-seeded cMD simulations showing numbered PCCA+ macrostates and MSM-derived connectivity. Highlighted regions identify nine macrostates along interconnected active–repressive exchange routes, while faded regions represent other macrostates, including partially unfolded pocket conformations. (**E**) Representative structures from the nine highlighted macrostates in (**D**); helix 12 is red. In (**D**) and (**E**), connection widths scale with transition probabilities at a 10-ns lag; only probabilities >0.001 are shown. (**F, G**) Projection of (**F**) BioEmu v1.1-generated conformations and (**G**) template-specific iterative AlphaFold2 ensembles onto the filtered RMSD landscape in (**A**). Representative conformations from (**F**) and (**G**) are shown in **fig. S18, A and C**, respectively. Directional labels (1–4 and i–iv) indicate structural relationships to active and repressive states.

We constructed an exploratory 100-microstate Markov state model (MSM) from the combined trajectories (**fig. S16, B and C**) and applied transition path theory (TPT) to identify pathways between the active and repressive microstates accounting for approximately 47% of the model’s reactive flux (**Fig. 4C and fig. S17**). Dijkstra shortest-path analysis assembled structurally connected sequences of sampled conformations along these routes. All ten highest-flux paths involved helix 12 disengagement from the LBD core and varying degrees of local disorder in helices 3, 11, and 12. Representative reconstructions followed shorter, inner routes (paths 1,2, and 7) that include partially unfolded conformations involving helix 12 disorder and pocket insertion (path 1; **movie S1**); middle routes (paths 4,5,6,8, and 9) that include relatively ordered helix 12 movement through a gating intermediate with limited local disorder (path 8; **movie S2**); and peripheral routes that extend deeper into the intermediate landscape (paths 3 and 10). Because most pathways traversed similar partially unfolded regions, we selected the top 3 paths (1–3) and the structurally distinct middle path 8, extracting 1,252 individual conformations to initiate independent 100-ns unbiased cMD simulations. The resulting 125.2 µs of aggregate TPT pathway-seeded cMD sampling was used to construct a separate kinetic model.

We used TICA-based clustering of the pathway-seeded cMD trajectories and the original cMD trajectories (apo, ligand and/or peptide-bound) to construct a reversible 500-microstate MSM, which was coarse-grained into 20 macrostates using robust Perron cluster analysis (PCCA+). We characterized active–repressive exchange by visualizing macrostate connectivity as a directed network (**Fig. 4D**) where arrow widths represent transition probabilities over the 10-ns lag time, with only probabilities exceeding 0.001 shown (**data S3**). Representative conformations from nine connected macrostates in the intermediate region traced interconnected routes through inactive-like, partially unfolded, disordered, and gating helix 12 conformations and pocket-insertion intermediates (**Fig. 4E**). The resulting network suggests several possible routes for active–repressive exchange through partially unfolded intermediates that converge on helix 12 gating conformations.

### Deep-learning ensembles recover features of the apo LBD gating landscape

The MD simulations provided a structural reference for asking whether deep-learning methods could recover two features of the proposed gating intermediates: partial unfolding of the orthosteric pocket and repositioning of helix 12. We first generated 10,000 PPARγ LBD structures using BioEmu version (v) 1.1 (*23*) with diffusion probabilistic model solver (DPM-Solver)–based sampling and projected them onto the global 2D-RMSD active-to-repressive landscape (**Fig. 4F and fig. S18A**). BioEmu v1.1 predominantly populated the active-like basin but also sampled gating-like and partially unfolded conformations resembling those observed in MD, without sampling the repressive basin. In comparison, 10,000 structures generated using BioEmu v2 (*24*) with elucidated diffusion model (EDM)–based equilibrium sampling occupied a more restricted native-like region and did not recover these intermediates (**fig. S18B**). This difference may reflect distinct conformational distributions learned during training, limited sampling of low-population intermediates, or differences in structural representation and sampling algorithms.

To complement the BioEmu predictions, we adapted an iterative AlphaFold2 (AF2) approach developed for *ab initio* prediction of protein folding intermediates without multiple sequence alignments (*25*). Because sequence-only predictions failed to recover the native PPARγ LBD fold, we introduced active or repressive crystal structures as templates and perturbed their distance information using uniform or Gumbel noise and sequence-separation masking. Strong perturbations produced misfolded structures, whereas milder perturbations preserved the LBD architecture while sampling intermediate and gating-like regions (**Fig. 4G and fig. S18C**). Of 800 AF2 predictions, 523 met the RMSD and MD-occupancy criteria for structural comparison. The retained conformations exhibited displacement of helices 3, 11, and 12 relative to the LBD core, resembling the tertiary rearrangements observed in SMOG, urea-induced unfolding, and HREMD simulations. Unlike MD, however, AF2 largely preserved α-helical secondary structure within these displaced regions, consistent with its reported helical bias (*25*). Active-template predictions sampled gating-like conformations extending toward the repressive basin, with helix 12 approaching the orthosteric pocket, whereas repressive-template predictions extended toward the active basin, with helix 12 adopting solvent-exposed orientations. Together, BioEmu v1.1 and template-guided AF2 recovered complementary structural features of the intermediate gating landscape identified by MD simulations, with BioEmu sampling partially unfolded conformations and AF2 capturing helix 12 rearrangements relative to the LBD core.

### Crosslinking mass spectrometry supports the intermediate apo LBD landscape

To test whether the simulated intermediates capture structural features of the apo LBD in solution, we mapped 21 previously reported apo PPARγ LBD lysine–lysine BS3 crosslinks identified by XL-MS (*20*) (**data S4**) onto crystal-derived and simulated conformations. In the active and repressive crystal structures used for MD, with missing loops reconstructed as needed, all 21 crosslinks satisfied a permissive Euclidean Cα–Cα distance cutoff of ≤30 Å (**Fig. 5A**). To account for crosslinker solvent accessibility, we calculated solvent-accessible surface distances (SASDs) between reactive lysine Nζ atoms and applied a ≤15 Å cutoff to allow for a modest tolerance for local conformational flexibility beyond the 11.4 Å BS3 spacer length. Under this criterion, ten crosslinks were unsatisfied in both crystal-derived states, three were satisfied in both, and eight were satisfied in only one (**Fig. 5B**). Four of the ten crosslinks unsatisfied in both states involved the flexible Ω-loop, which was modeled where crystallographic electron density was absent. Similar violations were observed in structures derived from apo PPARγ LBD crystals (PDB 1PRG and 3PRG; **fig. S19**).

**Fig. 5.**
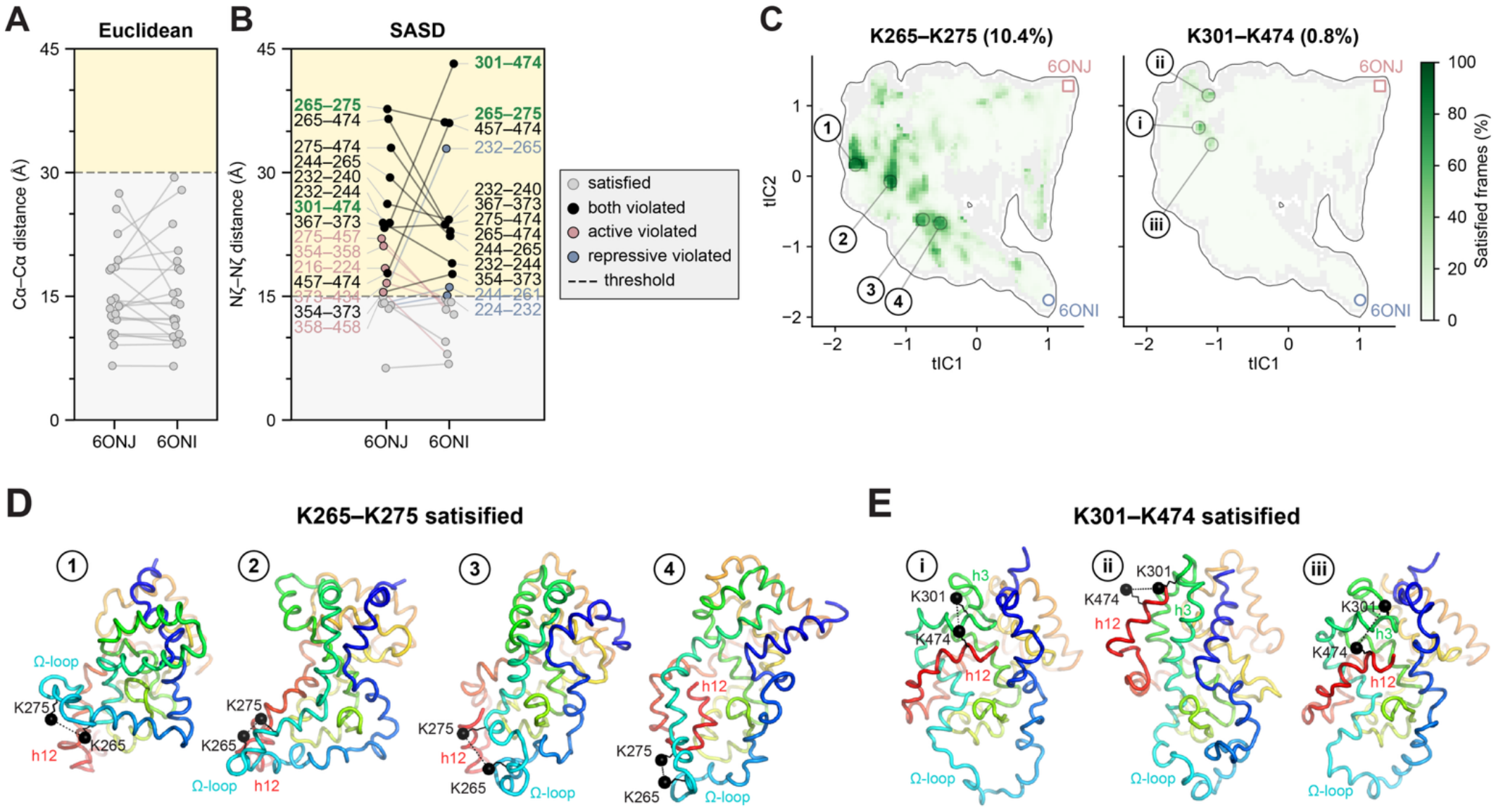
Crosslinking restraints support intermediate apo PPARγ LBD conformations. (**A**) Euclidean Cα–Cα distances and (**B**) solvent-accessible surface distances (SASDs) between lysine Nζ atoms for 21 previously reported BS3 lysine–lysine apo PPARγ LBD crosslinks evaluated in active (PDB 6ONJ) and repressive (PDB 6ONI) crystal-derived structures with reconstructed missing loops. Dashed lines and gray shading indicate the applied distance cutoffs and compatible ranges (≤30 Å for Cα–Cα; ≤15 Å for SASD). Bold green labels identify crosslinks preferentially satisfied deep within the intermediate landscape; yellow shading indicates distances above the cutoffs. (**C**) Local percentages of classified frames satisfying K265–K275 or K301–K474 SASD crosslink distances (≤15 Å) displayed on the combined cMD, aMD, and HREMD TICA landscape. Parenthesized values indicate overall percentages of classified frames satisfying each crosslink. Gray bins indicate regions with insufficient sampled frames (<50). Pink and blue markers show active and repressive reference positions, respectively. (**D, E**) Representative conformations satisfying (**D**) K265–K275 (1–4) or (**E**) K301–K474 (i–iii) SASD crosslink distances (≤15 Å) extracted from the corresponding labeled regions in (**C**). Black spheres mark lysine Nζ atoms.

We next applied the same ≤15 Å SASD criterion to individual simulated conformations and mapped the fractions of classified frames satisfying each crosslink (**fig. S20**) or yielding an unresolved SASD (**fig. S21**) onto the global cMD, aMD, and exploratory HREMD TICA landscape. Most crosslinks unsatisfied in one or both crystal-derived states were satisfied by conformations near the active or repressive basin. Two crosslinks—K265–K275 within the Ω-loop and K301–K474 bridging helices 3 and 12—were preferentially satisfied deeper in the intermediate gating landscape, away from both reference states (**Fig. 5C**).

To examine the structural basis of compatibility with these two crosslinks, we extracted representative structures from densely sampled regions of the TICA landscape. For K265–K275 (**Fig. 5D**), structure 1 lies deep within the intermediate landscape, whereas structures 2–4 lie progressively closer to the repressive basin and exhibit increasingly repressive-like helix 12 orientations. K265–K275 constrains the local geometry of the Ω-loop, leaving the accompanying helix 12 orientation undetermined by this crosslink alone. For K301–K474 (**Fig. 5E**), compatible intermediates exhibit a helix 12 orientation resembling that observed in antagonist-bound crystal structures of ERα (*26*), ERβ (*27*), and RARα (*28*), and in autorepressed apo crystal structures of seven nuclear receptors (*29–35*). The autorepressed apo structures have collapsed ligand-binding pockets, whereas the orthosteric pocket in the simulated apo PPARγ intermediates is partially unfolded and solvent exposed. This simulated K301–K474-compatible helix 12 orientation was sampled without applying crosslink restraints and differs from the orientation in our earlier rigid-body model in which we held the LBD core in an active-like conformation and used the crosslink to reposition helix 12 by approximately 90° relative to the AF-2 surface (*20*).

We also mapped crosslink satisfaction (**fig. S22**) and unresolved SASDs (**fig. S23**) across the pooled original and pathway-seeded cMD ensemble, in which 10.1% of classified frames satisfied the K265–K275 crosslink. Only 0.02% of pathway-seeded cMD frames satisfied K301–K474, compared with 0.8% of classified frames in the broader cMD, aMD, and HREMD ensemble (**Fig. 5C**). The measured crosslinks therefore support local structural features of the simulated intermediates that the apo LBD may sample during active–repressive exchange, including an autorepressed-like orientation of helix 12 that places K474 near K301 in the C-terminal region of helix 3.

## DISCUSSION

Nuclear receptor transcriptional regulation is often interpreted through ligand-stabilized active and repressive crystal structures, although graded ligand responses and apo LBD dynamics are not readily explained by a binary switch (*11*, *17*, *18*, *36*). Our integrated analyses support a heterogeneous apo LBD intermediate landscape in which partially unfolded orthosteric pocket conformations provide multiple possible routes for active–repressive exchange beyond a rigid helix 12 hinge motion. This landscape reflects a bipartite LBD architecture in which a relatively stable structural core (helices 1, 8, 9, and 10) anchors a dynamic orthosteric pocket involving helices 3, 11, and 12 and the Ω-loop. In the simulations, intermediates populating the inner and middle routes between active and repressive states show that local disruption of pocket-associated tertiary contacts permits helix 12 rearrangement and pocket exposure without global unfolding, providing a structural framework for the elevated solvent accessibility and conformational exchange observed experimentally (*14–18*). Our earlier rigid-body modeling used the K301–K474 crosslink as a restraint to reposition helix 12 while holding the LBD core in an active-like conformation (*20*). In the simulations here performed without crosslink restraints, the same crosslink was satisfied in conformations with an autorepressed-like helix 12 orientation and a partially unfolded, solvent-exposed orthosteric pocket.

The apo intermediate landscape may help explain how ligands access the orthosteric pocket and stabilize different helix 12 conformations. PPARγ agonists stabilize a coactivator-compatible, solvent-exposed helix 12, whereas covalent inverse agonists favor the pocket-inserted repressive conformation (*8*, *13*). Our previous PRE NMR data placed helix 12 near the β-sheet lining the orthosteric pocket in both the apo LBD and the repressive complex bound to T0070907 and an NCoR peptide, with PRE effects deeper into the pocket occurring at additional β-sheet residues in the apo LBD (*11*). The range of intermediate helix 12 orientations sampled in the simulations may explain this broader apo PRE pattern. Distinct pre- and post-covalent binding poses suggest further receptor rearrangement during inverse agonist binding (37). For noncovalent agonists, partial unfolding around the Ω-loop and helices 3 and 11 may expose a surface site for rapid formation of the encounter complex proposed in our two-step binding mechanism (38). The slower step could reflect rearrangement of the pocket and helix 12 as the agonist moves into its final orthosteric pose. Because we did not simulate ligand association, we cannot determine whether partial unfolding precedes initial binding or which route the agonist takes into the pocket.

Beyond their possible role in ligand binding, which of the partially unfolded intermediates contribute to active–repressive exchange in solution remains an open question. Folding experiments reveal differences in structural stability, although how closely urea-induced intermediates resemble those in the native apo ensemble remains unclear. Some regions of the MD starting structures required de novo modeling, particularly the Ω-loop preceding helix 3, which may influence the simulated intermediate ensemble. Enhanced-sampling trajectories began from crystal-derived active-like and repressive conformations, and finite HREMD sampling and the choice of paths used to seed cMD (*39*) may affect state coverage and estimated transition probabilities. Furthermore, the selected high-flux paths may capture only part of the conformational ensemble accessible to the apo LBD. For example, K301–K474 was preferentially satisfied deep within the broader intermediate landscape, whereas its satisfaction fraction was near zero in the combined original and pathway-seeded cMD ensemble. Whether conformations compatible with this crosslink lie along additional active–repressive exchange routes or are sampled during excursions away from those routes remains unresolved, and crosslink compatibility alone cannot establish their equilibrium populations or exchange rates. Finally, RXR heterodimerization, DNA binding, and other domains in full-length PPARγ may alter the intermediate ensemble landscape, though prior work has established that coregulator interaction and NMR studies of the isolated PPARγ LBD correlate with graded transcriptional response and gene expression in cells (*8*, *13*).

The proposed PPARγ gating mechanism has parallels in GPCRs, membrane transporters, and protein kinases, where intermediate conformations contribute to allosteric regulation (*40–47*). In PPARγ, the pocket can partially unfold while the LBD core remains folded, consistent with models of ensemble-based allostery in which regional folding equilibria modulate ligand binding and function (*48*, *49*). Across the nuclear receptor family, structural differences may constrain which intermediates each LBD can sample. REV-ERBs lack the canonical helix 12 and function primarily as repressors (*50–52*), whereas NMR studies suggest that Nurr1 favors a more active-like LBD ensemble (*53*). In the steroid receptors GR and AR, the C-terminal F-domain contacts the helix 8–9 loop and helps buttress helix 12 over the ligand pocket (*54*, *55*). Despite this variation, an ERα LBD crystal structure captured helix 12 in a position resembling the gating conformation sampled in our apo PPARγ aMD simulations (*56*).

If partial unfolding of the orthosteric pocket couples ligand access to movement of helix 12 into and out of the pocket, perturbing local contacts should alter both processes even when the LBD core remains folded. Rearrangements of helix 12 and the Ω-loop–helix 3 region during exchange may also expose transient pockets absent from the active and repressive crystal structures. Such pockets have been targeted pharmacologically in other proteins (*57–61*). A ligand that preferentially binds a PPARγ gating intermediate would allow us to test whether stabilizing that state alters coregulator recruitment and PPARγ-dependent transcription.

## METHODS

### Materials and reagents

Compounds were purchased from BioVision, Cayman Chemical, Sigma, and Tocris, except for previously synthesized covalent analogs whose identities were confirmed by ¹H NMR and mass spectrometry and whose functional and structural characterization with PPARγ was reported previously (*13*). Peptides corresponding to human NCoR1 ID2 (CoR; residues 2256–2278; DPASNLGLEDIIRKALMGSFDDK) and human TRAP220/MED1 ID2 (CoA; residues 638–656; NTKNHPMLMNLLKDNPAQD) were synthesized by LifeTein with C-terminal amidation, either unlabeled or bearing an N-terminal FITC label attached through a six-carbon aminohexanoic acid (Ahx) linker.

### Protein expression and purification

Human PPARγ LBD (residues 203–477, isoform 1 residue numbering; UniProt P37231-2) was expressed with a TEV-cleavable N-terminal 6xHis tag (6xHis-PPARγ LBD) in *Escherichia coli* BL21(DE3) cells using ZY autoinduction medium or M9 minimal medium supplemented with ^13^C-labeled glucose and/or ^15^N-labeled ammonium chloride. Autoinduction cultures were incubated at 37 °C for 5 hours, then shifted to 22 °C for 18 hours before harvesting by centrifugation. M9 cultures were grown at 37 °C and induced with 1 mM IPTG at an optical density (OD_600_) of 0.6, followed by overnight incubation at 22 °C before harvesting. Cells were lysed by sonication, and PPARγ LBD was purified by nickel-affinity chromatography. The 6xHis tag was removed using 6xHis-tagged TEV protease, and untagged PPARγ LBD was separated from the protease and uncleaved protein by a second nickel-affinity chromatography step, followed by size-exclusion chromatography. All chromatography was performed at 4 °C. For TR-FRET assays, PPARγ LBD was purified with the N-terminal 6xHis tag intact. Protein purity was assessed by SDS-PAGE, and samples were stored in 20 mM potassium phosphate (pH 7.4), 50 mM KCl, and 0.5 mM EDTA.

### Differential scanning fluorimetry (DSF)

Thermal denaturation of apo PPARγ LBD was monitored by differential scanning fluorimetry (DSF) using the GloMelt™ Thermal Shift Protein Stability Kit (Biotium). Purified, untagged apo PPARγ LBD was buffer-exchanged into 20 mM potassium phosphate (pH 7.4), 50 mM KCl, and 0.5 mM EDTA using a 10-kDa molecular weight cutoff (MWCO) centrifugal concentrator (Amicon Ultra, Millipore). Assays were performed in 384-well qPCR plates in 20-µL reactions containing 1.8 mg/mL protein, GloMelt dye (1:200 dilution according to the manufacturer’s protocol), and 0.1% (v/v) DMSO. Plates were briefly centrifuged at 2,000 rpm and analyzed on a QuantStudio 5 Real-Time PCR System (Applied Biosystems). Fluorescence was measured using the x1 excitation (470 ± 15 nm) and m1 emission (520 ± 15 nm) filters, without passive-reference normalization. Samples were equilibrated at 25 °C for 30 s, followed by a thermal scan from 25 °C to 95 °C at a ramp rate of 0.05 °C/s. Fluorescence profiles and apparent melting temperatures (T_m_) were analyzed using QuantStudio Design and Analysis software.

### Sample preparation for equilibrium folding and unfolding

Unfolding and refolding experiments were performed as previously described (*62*). A 10 M urea stock solution was prepared in 20 mM potassium phosphate (pH 7.4), 50 mM KCl, 0.5 mM EDTA, and 1 mM TCEP. For unfolding experiments, PPARγ LBD was diluted into solutions containing 0 to 9 M urea. For refolding experiments, PPARγ LBD was first incubated in 9 M urea for 6 h at 25 °C, followed by dilution into solutions containing 1 to 8 M urea. All samples were incubated at 25 °C for at least 16 h before measurements. Final protein concentrations were 6 or 12 μM for fluorescence and circular dichroism (CD) experiments and 80 μM for NMR measurements.

### Fluorescence emission and CD measurements

Fluorescence emission spectra were recorded from 300 to 400 nm following excitation at 280 nm using a Jobin Yvon Fluorolog-3 FL3-111 spectrofluorometer. Fluorescence measurements were performed in a 1-cm-path-length quartz cuvette. Far-UV CD spectra were acquired using a Chirascan VX CD spectrometer, scanning from 200 to 260 nm at 25 °C in a 1-mm-path-length cuvette. For thermal unfolding experiments, temperature was increased in 5 °C increments using a Peltier temperature controller. Average emission wavelengths (AEWs) were calculated as the fluorescence intensity-weighted mean wavelength across the emission spectrum.

### Data analysis and global fits of equilibrium folding/unfolding data

Data analysis and global fitting were performed in Igor Pro 9 (WaveMetrics) using a four-state monomeric equilibrium model adapted from previously described three-state unfolding formalisms (*62*, *63*). In the fitting of unfolding curves, refolding hysteresis and aggregation limit the interpretation of fitted populations as equilibrium populations. Three- and four-state models were compared using the corrected Akaike information criterion (AICc) and Bayesian information criterion (BIC), calculated from the fitted residuals and model parameters. Both criteria favored the four-state model, supporting the presence of an additional folding intermediate. CD and fluorescence datasets were normalized and globally fitted in Igor Pro. The absence of concentration dependence between 6 and 12 μM supported the use of a monomeric model, consistent with previous solution-state studies showing that apo PPARγ LBD is monomeric (*64*).

The four-state model assumes three sequential equilibria (N ⇌ I_1_ ⇌ I_2_ ⇌ U) with equilibrium constants *K*_1_, *K*_2_, and *K*_3_ describing the N → I_1_, I_1_ → I_2_, and I_2_ → U transitions, respectively:

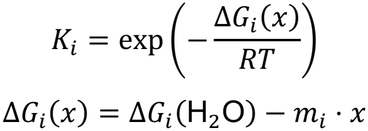

Here, Δ*G_i_*(H_2_O) is the free energy of unfolding in the absence of denaturant, *m_i_* is the denaturant dependence (*m*-value), *x* is the denaturant concentration, *R* is the universal gas constant, and *T* is the temperature in kelvins. The fractional populations of each conformational state are defined as:

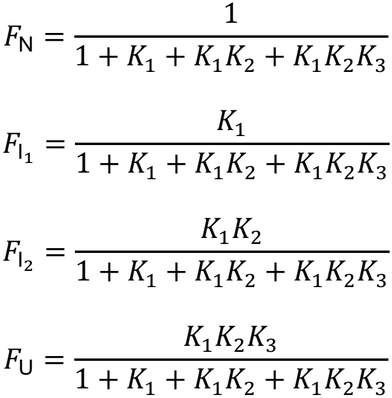

The normalized experimental signal, *Y*(*x*), was globally fit according to:

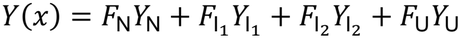

where *Y*_N_, *Y*_I1_, *Y*_I2_, and *Y*_U_ represent the intrinsic baseline signals corresponding to the native, two intermediate, and unfolded states, respectively, for each experimental observable.

### Atomic force microscopy (AFM)

Atomic force microscopy (AFM) images of apo PPARγ LBD were acquired using a Bruker Dimension Icon operating in PeakForce Tapping mode. Native and refolded apo PPARγ LBD samples were analyzed at a final protein concentration of 5 μM. Refolded protein was prepared by denaturation in 9 M urea followed by dialysis into native buffer. Insoluble material was removed by centrifugation at 10,000 rpm, and the clarified supernatant was retained for imaging. Samples were adsorbed onto freshly cleaved mica for 10 min, washed three times with 20 mM potassium phosphate (pH 7.4), 50 mM KCl, and 0.5 mM EDTA to remove unbound protein, and maintained in the same buffer during imaging. Imaging was performed using a soft cantilever with an effective spring constant of approximately 0.12 N m^-1^, a measured resonance frequency of 83.2 kHz, and a nominal tip-radius parameter of approximately 1.5 nm. PeakForce modulation was performed at approximately 1 kHz with an amplitude of 100 nm. Images were acquired over 500 × 500 nm scan areas at 256 × 256 pixel resolution and a scan rate of 0.9– 1.0 Hz. Images were processed using Bruker NanoScope Analysis software.

### TR-FRET assays

TR-FRET coregulator interaction assays were performed in black 384-well plates (Greiner), with 23-μL reactions containing 4 nM 6xHis-tagged PPARγ LBD, 1 nM LanthaScreen Elite Tb-anti-HIS antibody (Thermo Fisher), and 400 nM FITC-labeled TRAP220 coactivator or NCoR corepressor peptide in 20 mM potassium phosphate (pH 8.0), 50 mM KCl, 5 mM TCEP, and 0.005% Tween 20. Three PPARγ LBD preparations were compared: (1) native protein, diluted directly from a 5 μM stock; (2) dilution-refolded protein, unfolded overnight at 5 μM in 10 M urea and refolded by direct dilution into the TR-FRET master mix (2.4 μL into 3 mL), yielding approximately 8 mM residual urea; and (3) dialysis-refolded protein, unfolded overnight at 24 μM in 10 M urea, refolded by dialysis, and centrifuged to remove insoluble material before adjusting the soluble protein concentration to 5 μM. All three preparations were assayed at the same nominal protein concentration and adjusted to contain 8 mM residual urea. Dialysis-refolded PPARγ LBD was also assayed at 24 nM. Plates were incubated at 25 °C for 1 h and analyzed using a Synergy Neo plate reader (BioTek), with excitation at 340 nm and emission measured at 495 and 520 nm. Data were analyzed using GraphPad Prism, plotted as mean ± s.d., and fitted to a sigmoidal dose-response equation. Plotted means represent three technical replicates from one of two independent experiments.

### NMR spectroscopy

Two-dimensional (2D) [^1^H,^15^N]-TROSY HSQC NMR spectra were acquired at 298 K on Bruker spectrometers operating at 600 or 700 MHz and equipped with TCI or QCI cryoprobes, respectively. Samples were prepared in an NMR buffer containing 50 mM potassium phosphate (pH 7.4), 20 mM KCl, 1 mM TCEP, and 10% (v/v) D_2_O. Spectra used for the G258 chemical shift analysis were collected at 700 MHz using 100 μM ^15^N-labeled PPARγ LBD across apo, ligand-bound, and/or coregulator peptide-bound conditions detailed in **table S1**. Covalent ligands were incubated with PPARγ LBD overnight at 4 °C using two molar equivalents of ligand, followed by buffer exchange to remove excess ligand. Noncovalent ligands and peptides were added at least one molar equivalent relative to protein. Urea-dependent spectra were collected at 600 MHz using 80 μM ^15^N-labeled apo PPARγ LBD with 0–8 M urea in 1 M increments in the above NMR buffer. Spectra were acquired using TopSpin 3.0 (Bruker BioSpin) and processed and analyzed using NMRFx (*65*, *66*). The G258 resonance assignment was transferred from previously assigned rosiglitazone-bound PPARγ LBD (*18*) (BMRB 17975) across ligand- and peptide-bound conditions using the minimum chemical shift perturbation (CSP) procedure (*67*), aided by the well-resolved colinearly shifted G258 resonances. The rosiglitazone-bound PPARγ LBD assignments were also transferred to the apo-PPARγ LBD using 3D HNCO, HNCA, and HN(CO)CA data collected using a ^13^C,-^15^N-labeled PPARγ LBD sample in NMR buffer and transferred to ^15^N-labeled apo PPARγ LBD in the urea titrations using the minimum chemical shift perturbation (CSP) procedure (*67*) by following urea-induced chemical shift perturbations (CSPs) at 1 M urea increments.

### Coordinate preparation for MD simulations

Starting coordinates were obtained from three PPARγ LBD crystal structures: apo active-like (PDB 3PRG), active (PDB 6ONJ), and repressive (PDB 6ONI). For PDB structures 6ONJ and 6ONI, four systems were prepared for each structure: the crystallized holo state (ligand- and peptide-bound), ligand-bound (peptide removed), peptide-bound (ligand removed), and apo (both ligand and peptide removed). For 6ONI-derived systems retaining the covalent inverse agonist T0070907, ligand parameterization followed our previously described methods (*19*). For ligand-free systems derived from 6ONI, the T0070907 atoms and the T0070907–Cys285 covalent bond were removed, and Cys285 was restored to a standard neutral cysteine (thiol form, residue name CYS) before protonation-state assignment. Missing protein regions, primarily loops, were reconstructed using MODELLER (*68*), and protonation states of titratable residues were assigned using the H++ server (*69*) at pH 7.4. Ligand partial atomic charges were calculated using the R.E.D. Server (*70*) with RESP charge fitting, and remaining ligand parameters were assigned using the General AMBER Force Field (GAFF) (*71*). Protein parameters were assigned using the AMBER ff14SB force field (*72*).

### Conventional MD (cMD) simulations

cMD simulations were performed in explicit solvent with GPU-accelerated AMBER 24 (pmemd.cuda) and AmberTools 25 (*73*, *74*), following methods similar to those previously described for PPARγ LBD (*19*). Each system was solvated in a truncated-octahedral box with a 10-Å buffer of TIP3P water, neutralized with counterions, and adjusted to 50 mM KCl. Systems underwent a nine-stage minimization and equilibration protocol at 310 K with progressive release of positional restraints on protein heavy atoms. An initial minimization and a 30-ps NVT equilibration were performed with restraints of 5 kcal mol^−1^ Å^−2^, followed by three minimizations with restraints of 2, 0.1 and 0 kcal mol^−1^ Å^−2^. Systems were then equilibrated under NPT conditions for 10 ps with restraints of 1 kcal mol^−1^ Å^−2^, 10 ps with 0.5 kcal mol^−1^ Å^−2^, and 20 ps with 0.5 kcal mol^−1^ Å^−2^ applied to backbone atoms only, concluding with 200 ps of unrestrained NPT equilibration. Hydrogen mass repartitioning (*75*), implemented with ParmEd, was applied during production simulations. This enabled a 4-fs time step with SHAKE constraints on bonds involving hydrogen. Temperature was maintained at 310 K using Langevin dynamics with a collision frequency of 3 ps^−1^. Pressure was maintained at 1 bar using a Monte Carlo barostat with a relaxation time of 2 ps. Long-range electrostatic interactions were treated using particle mesh Ewald with an 8-Å real-space cutoff. Coordinates were saved every 10 ps. Three independent 1-μs production simulations were performed for each of the nine systems using independently randomized initial velocities. All saved production frames were retained for analysis.

### Urea cMD simulations

Conventional MD simulations in 8 M urea and water controls were performed in triplicate using GROMACS (*76*), following previously published protocols (*63*, *77*). Starting coordinates included the apo crystal structure (PDB 3PRG) and apo systems derived from the active (PDB 6ONJ) and repressive (PDB 6ONI) crystal structures, prepared as described above. Control systems were solvated in cubic boxes containing SPC water. Urea molecular coordinates were generated using Avogadro as previously described (*63*), with force-field parameters obtained from a previous study (*78*). For the 8 M urea systems, water molecules were replaced with urea at a urea-to-water molecular ratio corresponding to approximately 8 M urea, as described previously (*79*). Systems were neutralized with counterions, energy-minimized using the steepest-descent algorithm, and equilibrated sequentially under NVT and NPT conditions (100 ps each) with positional restraints and a 2-fs time step. Production simulations were performed for 1 μs in the NPT ensemble at 300 K and 1 bar using the Nosé–Hoover thermostat and Parrinello–Rahman barostat. Bond constraints were applied using the LINCS algorithm, and long-range electrostatics were treated using particle mesh Ewald with a real-space cutoff of 0.9–1.0 nm.

### SMOG simulations

Structure-based (Gō-like) simulations were performed using SMOG2 version 2.4.5 (*80–82*) and GROMACS 2023.5 (*83*). Apo PPARγ LBD coordinates derived from PDB 3PRG, 6ONJ and 6ONI were converted into all-atom structure-based models (SMOG2 default all-atom model) in which native contacts define a minimally frustrated energy landscape. Native contacts were identified with the shadow contact map: 6.0-Å cutoff, 1.0-Å shadowing radius, and a minimum sequence separation of |i − j| > 3. This yielded 2,560 (3PRG), 2,732 (6ONI) and 2,739 (6ONJ) native contacts. Simulations were performed without explicit solvent, as defined by the SMOG framework. Temperature replica-exchange MD (T-REMD) simulations were performed using GROMACS multidir with 16 replicas at nominal temperature parameters of 100, 102, 104, 106, 106.5, 107, 107.5, 108, 108.5, 109, 109.5, 110, 112, 114, 116 and 118. Temperature settings represent effective SMOG model parameters rather than physical temperatures. This range was selected after screening over a broader temperature range, because it sampled native, intermediate, and unfolded conformational states. Simulations used stochastic dynamics with a time step of 0.002 in SMOG reduced units and without bond constraints. Each replica was equilibrated for 5 × 10^6^ steps without exchange, followed by 1 × 10^8^ production steps with replica exchange attempted every 200 steps. Simulation lengths are reported in model time units and are not calibrated physical times. Trajectories were demultiplexed prior to analysis. Q was defined as the number of native contacts whose distance was within 1.5 times the native distance. Q values represent cumulative counts across all replicas and were not normalized between models because the three models differ in their total numbers of native contacts. RMSD and PCA were performed using GROMACS modules through Python-based Jupyter notebooks, with NumPy and Matplotlib used for data processing and visualization.

### Accelerated molecular dynamics (aMD)

Accelerated MD (aMD) simulations were initiated from the final restart coordinates of the corresponding 1-µs cMD trajectories using the AMBER dual-boost protocol (*84*). For each system and replicate, the average total potential energy (⟨E_PTOT_⟩, from the full 1-µs cMD) and the average dihedral energy (⟨E_DIHED_⟩, from 1,000 frames evenly spaced over the cMD trajectory) were used to calculate the boost parameters as E_thresh,P_ = ⟨E_PTOT_⟩ + 0.16 N_atoms_ with α_P_ = 0.16 N_atoms_, and E_thresh,D_ = ⟨E_DIHED_⟩ + 4 N_res_ with α_D_ = 0.8 N_res_, where N_atoms_ is the total number of atoms and N_res_ the number of solute residues, including ligand and peptide residues. aMD production used a 2-fs time step, with all other conditions as for cMD, and coordinates were saved every 10 ps. Three independent 1-µs aMD simulations were performed for each system. Structural analyses used unweighted aMD frames, and no energetic reweighting was applied. Projections that include aMD frames therefore represent sampling distributions, not equilibrium populations.

### Structural landscape of PPARγ LBD crystal structures

PPARγ LBD crystal structures available in the Protein Data Bank (PDB) as of January 2026 were identified using PDB BLAST (≥90% sequence identity, ≥70% coverage), yielding 368 entries. Individual PPARγ LBD chains were extracted and curated using ProDy (*85*) in Google Colab. Protein chains shorter than 100 residues and chains not annotated as PPARγ were removed, and PPARγ identity was confirmed by sequence comparison. Coregulator peptides, ligands, solvent, ions, and other heteroatoms were removed, yielding 620 individual PPARγ LBD chains. The chain list and ligand/peptide annotations are provided in **data S1**. Regions lacking modeled coordinates, including flexible loops and occasionally helix 12, were reconstructed using MODELLER 10.8 (*68*), with residues 203–477 of human PPARγ isoform 1 (UniProt P37231) as the target sequence and one model per chain. The resulting structures were energy-minimized using the cMD protocol described above. They were then relaxed by 10-ns cMD simulations in AMBER (ff14SB, TIP3P, 310 K, 4-fs time step with hydrogen mass repartitioning), saving 1,000 frames per chain. All frames from the relaxation trajectories were used in subsequent structural analyses, with each chain contributing equally. These structures describe crystallographic structural coverage and were not used to estimate apo populations.

### Hamiltonian replica-exchange molecular dynamics (HREMD) simulations

HREMD simulations were performed starting from apo active-like (PDB 3PRG), active (PDB 6ONJ), and repressive (PDB 6ONI) PPARγ LBD conformations, with ligands and coregulator peptides removed as described above. Systems were prepared in GROMACS with the AMBER99 force field and TIP3P water. Enhanced conformational sampling was performed using replica exchange with solute tempering (REST2) in GROMACS 2023.5 (*83*) coupled to PLUMED 2.9.2 (*86*). All replicas were maintained at a physical temperature of 310 K, while the protein Hamiltonian was scaled across the replica ladder to enhance conformational sampling without increasing the physical temperature. Hamiltonian scaling was implemented using the PLUMED partial-tempering approach. All protein atoms were designated as the scaled region, and a dimensionless parameter λ controlled the modified interactions: protein Lennard-Jones well depths and proper-dihedral force constants were scaled by λ, and protein partial charges by √λ. The unscaled physical Hamiltonian was retained at λ = 1, whereas intermediate replicas (λ < 1) used progressively reduced interaction strengths. The scaling range was empirically optimized for the PPARγ LBD. Preliminary temperature-screening and Hamiltonian-scaling simulations were used to identify conditions that promoted conformational transitions while maintaining potential-energy overlap between neighboring replicas. Scaled topologies were validated by energy reruns comparing individual energy terms of the λ = 1 topology with those of the unmodified topology. The replica-exchange implementation was independently tested before production simulations. A 64-replica REST2 ladder with geometric spacing was constructed between λ_max_ = 1 and λ_min_ = T_0_/T_max_ = 310/520 = 0.5962. The spacing was densest near λ = 1: λ_i_ = λ_min_ + 1 − g_i_, where g_i_ are 64 geometrically spaced values from λ_min_ to 1. Replica 1 is the unscaled Hamiltonian. All 64 replicas were equilibrated for 20 ns without exchange, followed by approximately 450 ns of production HREMD per replica at 310 K with a 2-fs time step. Exchanges between neighboring Hamiltonians were attempted every 1,000 steps (2 ps).

### Trajectory and structural analysis

Principal component analysis (PCA) was performed using CPPTRAJ (*87*). Solvent, ions, ligands, and peptides were removed, and trajectories were reduced to the Cα atoms of PPARγ LBD residues 203–477. For cMD PCA, the three replicate trajectories for each condition were concatenated in replicate order [1– 3]. For the 6ONI- and 6ONJ-derived conformations, condition-specific trajectories were then concatenated in the order apo, peptide-bound, ligand-bound, and holo. The complete cMD dataset was generated by concatenating the 6ONI, 6ONJ, and 3PRG datasets. For each PCA, frames were superposed on the Cα atoms, first to the first frame and then to the average structure. The Cα covariance matrix was diagonalized, and the same frames were projected onto the leading modes. PCA of the combined cMD dataset defined the cMD conformational space. The same workflow was applied independently to the complete aMD dataset. Finally, the complete cMD and aMD datasets were combined, and PCA was recalculated to define a common cMD+aMD conformational landscape.

For HREMD, simulations initiated from PDB 3PRG, 6ONI, and 6ONJ each generated 64 trajectories, which were demultiplexed to follow configurations exchanging among the Hamiltonian scaling states. The trajectories were converted from GROMACS to AMBER NetCDF format, reduced to PPARγ LBD Cα atoms, and concatenated in ascending scaling-state order to generate separate HREMD datasets for each starting structure. Each HREMD dataset was then appended independently to the global cMD+aMD dataset, generating three cMD+aMD+HREMD datasets. To prevent the larger HREMD datasets from dominating the PCA, every 20th HREMD frame was retained, while all cMD and aMD frames were included. PCA was then calculated independently for the three combined datasets to visualize the expanded conformational sampling achieved by HREMD relative to cMD and aMD. Because each PCA basis was fitted separately, principal components from different analyses are not directly comparable. No frame weighting was applied, so density projections represent sampling distributions of the pooled simulations.

To construct the global 2D-RMSD landscape, Cα root mean square deviations (RMSDs) were calculated using CPPTRAJ (*87*) relative to the crystallized active (PDB 6ONJ) and repressive (PDB 6ONI) conformations. The combined cMD+aMD dataset was supplemented with the 10 ns relaxation trajectories of 620 PPARγ LBD chains derived from 368 crystal structures. The flexible N-terminal residues 203–206 and Ω-loop residues 258–277 were excluded from structural alignment and RMSD calculation to minimize contributions from highly mobile regions. Each frame was represented by two RMSD coordinates corresponding to its deviation from the active and repressive references, respectively. Representative conformations were extracted from the resulting landscape for subsequent structural comparison.

### Active–repressive conformational pathway sampling from combined cMD, aMD, and HREMD simulations

Time-lagged independent component analysis (TICA) was performed on the combined cMD, aMD, and HREMD simulation trajectories to identify collective motions associated with active–repressive conformational exchange in the PPARγ LBD. The dataset comprised 2,708,971 frames, consisting of 540,000 cMD and 540,000 aMD frames, obtained by retaining every fifth saved frame from all nine systems and their three replicates, together with 1,628,971 frames from 15 HREMD trajectories used at full resolution. HREMD trajectories were selected by RMSD analysis to retain those sampling the active–repressive landscape while excluding high-RMSD drift; these comprised λ indices 26, 34, 37 and 58 from PDB 6ONI; 5, 7, 8, 42, 54 and 59 from PDB 6ONJ; and 1, 3, 14, 45 and 50 from 3PRG; with 6ONI trajectories 26 and 34 truncated at frames 95,510 and 55,990, respectively, because of late high-RMSD deviations. Input feature vectors were constructed from a multidimensional structural representation (*88*) comprising three components: Cα RMSDs (nm) relative to the active (PDB 6ONJ) and repressive (PDB 6ONI) crystal structures; the Euclidean distance (nm) between the geometric centers of the Cα atoms of helix 12 (residues 467–477) and the β-sheet (residues 337–348), which tracks helix 12 repositioning relative to the orthosteric pocket, consistent with the NMR chemical shift behavior of G258 near the β-sheet (**Fig. 1, A and B**); and Cα contact strengths for 452 residue pairs that are in contact (Cα–Cα distance < 8 Å) in the PDB 6ONJ reference structure, have a sequence separation of at least 4, and exclude residues 203–206 and 258–277. Contact strengths were calculated as c_ij_ = exp(−d_ij_/d_0_), where d_ij_ is the Cα–Cα distance and d_0_ = 1 nm, yielding continuous values between 0 and 1 that approach 1 at short distances and 0 at long distances. The resulting 455 features were used without additional block scaling.

TICA was performed with deeptime 0.4.5, retaining three components. Lag times of 10, 100 and 500 feature rows were evaluated, and a lag of 100 rows was used; because cMD and aMD frames were subsampled and HREMD frames were not, one row corresponds to 50 ps for cMD and aMD and to the saved-frame interval for HREMD. Features were organized into 33 segments, comprising 18 cMD and aMD system-condition blocks, each containing three concatenated replicates, and 15 HREMD trajectories, and lagged quantities were estimated within segments. The first three global TICA coordinates were discretized into 100 microstates using K-means clustering implemented in scikit-learn (20 initializations; random seed 42). The resulting discretization provided broad coverage of the populated landscape without excessive fragmentation, with convergence of the K-means optimization. An exploratory 100-microstate Markov state model (MSM) was constructed using deeptime with a lag time of 200 frames. Because this model combines unbiased, accelerated, and Hamiltonian-scaled sampling, it was used only to select candidate structural routes; its transition probabilities and fluxes were not interpreted as physical apo exchange kinetics. TPT was applied to identify candidate reactive pathways connecting the active-like (PDB 6ONJ) and repressive-like (PDB 6ONI) ensembles. Source and target states were defined as microstates containing frames within 0.2 nm Cα RMSD of the corresponding reference structures: 6ONJ-like microstates 4, 49, 55, 74, 77, 92 and 99, and 6ONI-like microstates 1, 10, 48 and 82. The reactive flux was decomposed into 413 pathways, which were ranked by flux capacity.

The ten highest-flux pathways, which together accounted for 47.25% of the decomposed flux, were retained for structural analysis. To obtain structural representations of these pathways, we used Dijkstra’s shortest-path algorithm implemented in SciPy (*89*) to construct connected sequences of sampled conformations. Graph nodes were frames sampled from each microstate along a pathway, comprising up to 25,000 frames per microstate together with the 200 frames closest to the microstate median. Graph connectivity was defined using the first two TICA coordinates and the RMSDs to 6ONJ and 6ONI and the helix 12–β-sheet distance, each z-scored, with the helix 12–β-sheet distance weighted fourfold. Directed edges connected each frame to its 50 nearest neighbors within a microstate and to frames in the next microstate along the pathway, and were permitted only within TICA and descriptor distance thresholds of initially 0.10 and 0.80 z-units. Edge costs were defined as 12|ΔTICA|^2^ + 5|Δdescriptors|^2^ plus quadratic penalties, weighted 6, 6 and 12 for the two RMSDs and the helix 12–β-sheet distance, for descriptor changes opposite to the direction of progression toward the 6ONI ensemble. When no connected route existed, both thresholds were relaxed by a factor of 1.1, up to ten times; pathway 8 required two relaxations. The reconstructed sequences were used to visualize candidate structural routes and select starting conformations for subsequent unbiased cMD simulations. Consecutive frames in a reconstructed sequence may originate from different simulations. Because these reconstructions depend on the chosen edge costs and connectivity thresholds, they represent candidate structural routes rather than observed kinetic trajectories and do not independently establish transition direction, timing, or pathway probability.

### Pathway-seeded unbiased cMD simulations and active–repressive kinetic modeling

Starting conformations were extracted from Dijkstra-reconstructed TPT pathways 1–3 and 8, with up to 400 structures selected per pathway. Longer pathways were subsampled at approximately equal intervals along the reconstructed structural sequences, while preserving microstate boundaries. This yielded 309, 302, 340 and 301 conformations from pathways 1, 2, 3 and 8, respectively; one pathway-8 conformation originating from a ligand-bound aMD trajectory was excluded. A total of 1,252 starting conformations were selected. Structures were prepared using pdb4amber and tleap (ff14SB), solvated in truncated-octahedral boxes of TIP3P water with a 10-Å buffer and approximately 50 mM KCl, and subjected to hydrogen mass repartitioning. Independent 100-ns unbiased cMD simulations were performed from each starting conformation using AMBER26 (pmemd.cuda), with randomly assigned initial velocities at 310 K and otherwise the same production conditions as above (4-fs time step; coordinates saved every 10 ps). This yielded 125.2 µs of aggregate sampling. The resulting trajectories were combined with the original cMD dataset and represented by structural features comprising Cα contacts, active and repressive reference RMSDs, and the helix 12–β-sheet distance, defined as above. The original cMD dataset comprised 27 cMD trajectories (nine systems × three replicates; apo, ligand-bound, peptide-bound and holo systems derived from 6ONI and 6ONJ, and apo 3PRG). Atoms other than the PPARγ Cα atoms were removed before featurization. No aMD or HREMD frames contributed transition counts. The combined dataset comprised 1,279 independent trajectories and 15,220,000 frames. TICA (three components; lag 0.1 ns) was applied to the combined dataset, followed by mini-batch K-means clustering into 500 microstates (random seed 42). A reversible maximum-likelihood MSM was estimated using deeptime at a 10-ns lag time, with each of the 1,279 trajectories treated independently. Model consistency was assessed using implied timescales (lag times of 1–15 ns) and Chapman–Kolmogorov tests (10–40 ns, 20 metastable sets). The 500 microstates were then coarse-grained into 20 macrostates using PCCA+. Macrostate connectivity was calculated from the coarse-grained transition matrix at the 10-ns lag. Directed transitions with probabilities greater than 0.001 were retained for network visualization; this probability threshold was not converted into a transition time.

### Deep-learning-based conformational ensemble prediction

Conformational ensembles of the PPARγ ligand-binding domain (LBD) were predicted using BioEmu v1.1 (*23*), BioEmu v2 (*24*), and a template-guided adaptation of iterative AlphaFold2 (AF2-*ab initio*) (*25*). For both BioEmu models, 10,000 conformations were sampled using the PPARγ LBD amino acid sequence (residues 207–477, PPARγ1 numbering; UniProt P37231-2). BioEmu v1.1 sampling employed the pretrained model with structural filtering enabled to exclude unphysical backbone geometries and steric clashes, whereas BioEmu2 used the pretrained equilibrium sampling model without ligand or coregulator conditioning. Generated structures were processed using MDTraj v1.11.2 (*90*) and projected onto the combined two-dimensional Cα RMSD landscape constructed from cMD, aMD, and filtered HREMD trajectories. RMSDs relative to the active-like (6ONJ) and repressive-like (6ONI) crystal structures were calculated following structural alignment using residues 207–257 and 278–477.

For template-guided AF2-*ab initio*, apo LBD models derived from the active-like (PDB 6ONJ) and repressive-like (PDB 6ONI) crystal structures were independently used as starting templates in ColabDesign. Template-derived residue-distance distributions (distograms) were iteratively updated using predicted distances and atomic coordinates, with Gumbel or uniform noise introduced to promote conformational diversity. Noise amplitudes were progressively attenuated over 50 iterations using a linear decay schedule. Eight parameter combinations were evaluated for each template, varying noise distribution (Gumbel or uniform), sequence-separation masking (1 or 4 residues), and recycling (0 or 2 cycles), with dropout disabled, generating 800 conformations. All 800 conformations were initially examined. Stronger iterative perturbations frequently produced substantial structural deviations extending beyond the MD-sampled conformational landscape. These conformations were excluded using a Cα RMSD cutoff of 10 Å relative to both reference structures and an MD-occupancy filter, defined using a 400 × 400-bin histogram of conventional MD, accelerated MD, and HREMD conformations, expanded by two bins. The combined criteria excluded 277 conformations, retaining 258 active-template and 265 repressive-template conformations for structural comparison. No additional pLDDT-based filtering was applied. RMSDs were calculated following structural alignment using residues 207–257 and 278–477 (PPARγ1 isoform numbering). Representative gating-like conformations were identified from both Gumbel- and uniform-perturbed ensembles, including masking thresholds of 1 and 4 residues and recycling settings of 0 and 2, and examined using PyMOL.

### Mapping chemical crosslinking data to experimental and simulated structures

Xwalk v0.6 (*91*) was used to evaluate 21 previously reported apo PPARγ LBD lysine–lysine BS3 crosslinks (*20*). Crosslink compatibility was assessed using Euclidean Cα–Cα distances ≤30 Å and solvent-accessible surface distances (SASDs) between explicitly specified lysine Nζ atoms ≤15 Å. The SASD criterion includes approximately 3.6 Å of tolerance beyond the nominal 11.4 Å BS3 spacer length. SASD searches used maximum distances of 50 Å for crystallographic structures and 30 Å for MD conformations. Calculations used isolated, protein-only LBD models with side chains retained and no Xwalk side-chain-removal options supplied. MD-frame preparation was performed on temporary PDB copies. For inputs containing the composite T00 residue at Cys285, the 10 existing cysteine atoms were retained, the 26 attached ligand atoms were removed, and the retained residue was renamed CYS. Existing protein atoms, hydrogens, and coordinates were preserved, and histidine residue names were standardized (HID/HIE/HIP → HIS) for Xwalk compatibility. No hydrogens were added or coordinates relaxed during MD-frame preparation. Crystallographic comparisons used active-like (PDB 3PRG) (*22*), active (PDB 6ONJ) (*11*), and repressive (PDB 6ONI) (*11*) structures, as well as chains A and B of PDB 1PRG (*22*), with ligands and peptides removed where present and missing regions reconstructed as described above. Existing hydrogens were retained in the MD-prepared crystallographic structures of 3PRG, 6ONJ, and 6ONI, whereas hydrogens were added to the prepared structures of 1PRG chains A and B using OpenMM v8.4 at pH 7.0 with existing heavy-atom coordinates fixed. Histidine residue names were standardized as described for MD conformations. For crystallographic comparisons, Xwalk code −1 was classified as a search-limit result and codes −2 through −5 as other unresolved SASDs. Neither category was assigned a numerical SASD or considered satisfied.

Simulation analyses included 2,708,971 conformations from the combined cMD, aMD, and filtered exploratory HREMD landscape and, separately, 15,220,000 conformations comprising 2,700,000 original and 12,520,000 pathway-seeded cMD frames. Conformations and TICA coordinates were matched using source-trajectory frame indices and global frame identifiers. Custom Python scripts classified finite nonnegative SASDs ≤15 Å as satisfied, finite SASDs >15 Å as distance-violated, and Xwalk codes −1 through −5 as unresolved under the calculation settings. Each TICA landscape was divided into an 80 × 80 grid, and satisfaction and unresolved percentages were calculated separately for each crosslink relative to classified frames within each bin. Bins containing fewer than 50 classified frames were masked gray, unsampled bins were left blank, and counts and percentages were unsmoothed. Combined original and pathway-seeded percentages were calculated from pooled counts. Percentages represent unweighted frame fractions rather than equilibrium populations. Representative K265–K275- and K301–K474-compatible conformations were selected from supported local maxima in the satisfaction maps, retrieved from their source trajectories using MDTraj v1.11.2 (*90*), and aligned for visualization.

### AI-assisted generation of MD trajectory analysis scripts

AI tools including Gemini (Carbon), ChatGPT (GPT-6+ Astra), and Claude (Opus 5.5) were used to assist with writing scripts for running and analyzing MD trajectories, and mapping experimental crosslinks onto simulated PPARγ LBD conformations.

## CODE AVAILABILITY

Code and scripts for running and analyzing the simulation data reported in this manuscript have been deposited in GitHub (https://github.com/kojetinlab/PPARg_LBD_apo_conformational_landscape).

## ACKNOWLEDGMENTS

This work was supported by the National Institutes of Health (NIH) grant R01DK124870 and T32CA009582. Vanderbilt NMR instrumentation was supported by grants from the NSF (0922862) for the 900 MHz spectrometer in 2009, NIH (S10RR025677) for console upgrades on all biomolecular NMR spectrometers in 2009, a Vanderbilt Trans-Institutional Programs (TIPs) grant to purchase the IVDr equipment in 2019, NIH supplement (R35GM118089-04S1) for the helium liquefier in 2019, NIH (S10OD034276) for a new 800 MHz spectrometer in 2024; matching funds were provided by Vanderbilt University for all these grants. AFM measurements were conducted at the Vanderbilt Institute of Nanoscale Science and Engineering (VINSE); we thank Dr. Dmitry Koktysh for assistance. This work leveraged the resources provided by the Vanderbilt Advanced Computing Center for Research and Education (ACCRE), a collaboratory operated by and for Vanderbilt faculty. The contents of this publication are solely the responsibility of the authors and do not necessarily represent the official views of NIH or NSF and their corresponding institutes or directorates, respectively.

## AUTHOR CONTRIBUTIONS

Conceptualization: M.N.K.G. and D.J.K.

Formal analysis: M.N.K.G., J.R., A.D.H., C.A.M., B.M., J.S., P.R.G., D.J.K.

Funding acquisition: D.J.K.

Investigation: M.N.K.G., J.R., A.D.H., C.A.M., B.M., J.S.

Project administration: D.J.K. Resources: D.Z., P.R.G., T.M.K.

Software: M.N.K.G. Supervision: D.J.K.

Visualization: M.N.K.G. and D.J.K.

Writing—original draft: M.N.K.G. and D.J.K.

Writing—review & editing: M.N.K.G., J.R., A.D.H., C.A.M., B.M., J.S., D.Z., T.M.K., P.R.G., D.J.K.

## DATA, CODE, AND MATERIALS AVAILABILITY

The datasets generated during and/or analyzed during the current study include previously published data used for this work include previously reported NMR data (8, 13); chemical crosslinking mass spectrometry data (20), and crystals structures deposited in the PDB as indicated. Code and scripts for running and analyzing the simulation data reported in this manuscript have been deposited in GitHub (https://github.com/kojetinlab/PPARg_LBD_apo_conformational_landscape). All other data, code, and materials generated are available upon request to the corresponding authors.

