## Supporting Information for "An intermediate conformational landscape links active and repressive states of PPARγ"

* Corresponding authors. E-mail: mithun.nag.karadi.giridhar@vanderbilt.edu (MNKG) and douglas.kojetin@vanderbilt.edu (DJK)


The PDF file includes:

**Figs. S1–S23**

**Table S1**

**Legends for Movies S1 and S2**

**Legends for Data S1–S4**

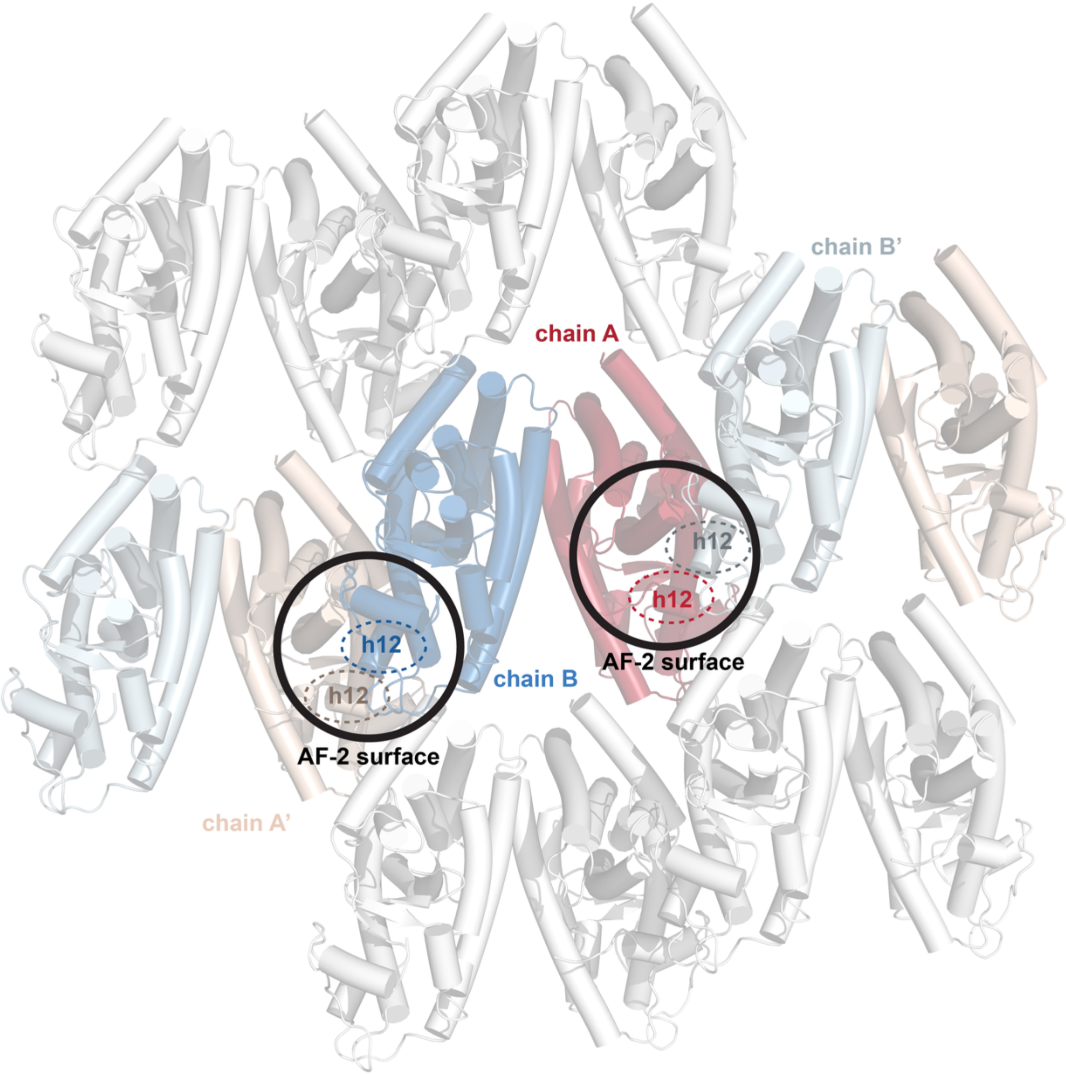


**Fig. S1. Distinct “active” and “inactive” AF-2 helix 12 (h12) conformations in apo PPARγ LBD crystals stabilized by crystal lattice contacts.** Using PDB 1PRG as an example, chain B h12 (inactive conformation; blue and grey) docks into the AF-2 coregulator interaction surface of an adjacent chain A molecule and contacts the Chain A h12 (active conformation; beige and red); these surface interactions, which are repeated throughout the crystal, are indicated by a black circle.

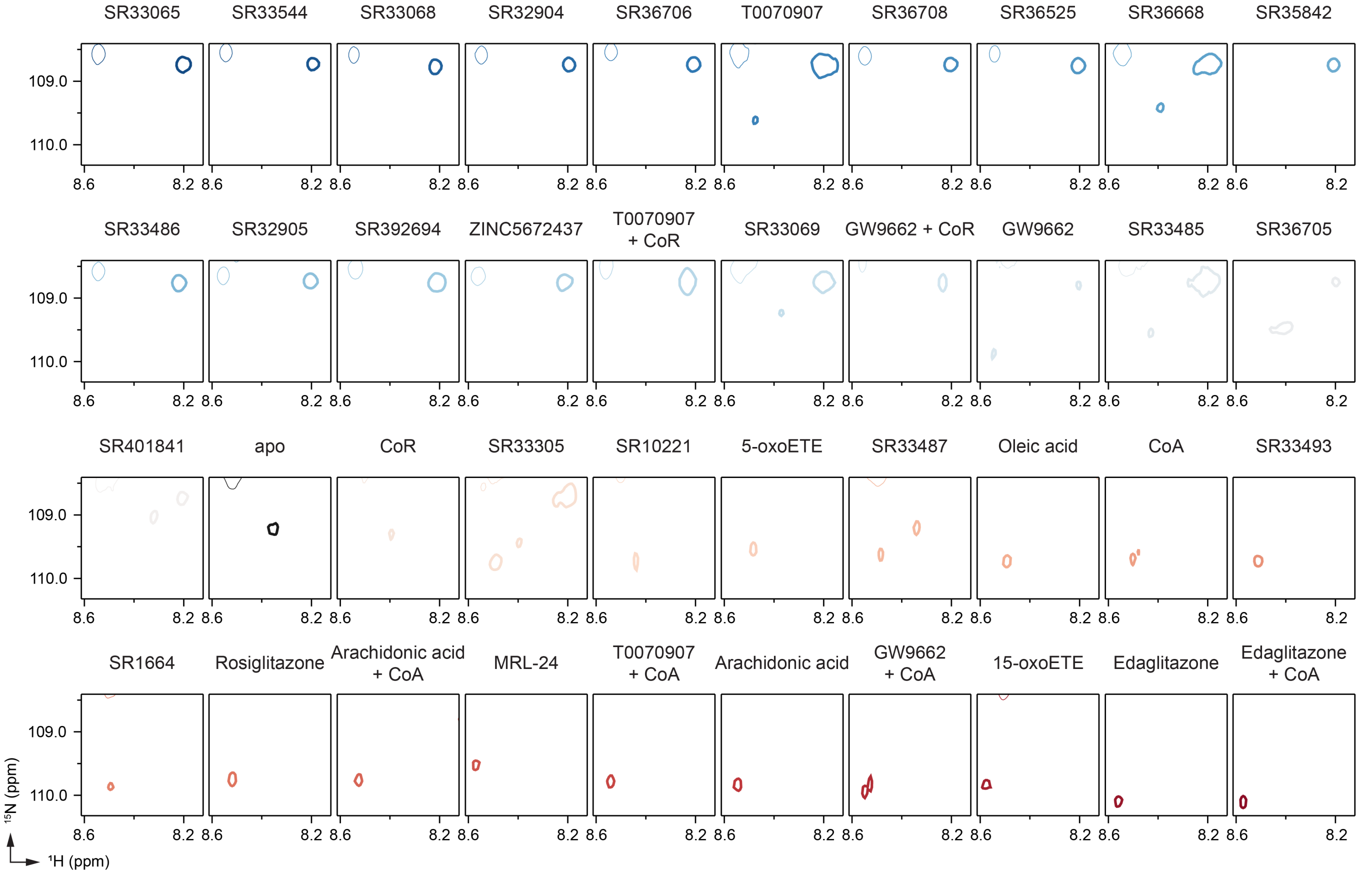


**Fig. S2. Individual 2D [$^{1}H$,$^{15}N$]-TROSY-HSQC spectra of $^{15}N$-labeled PPARγ LBD in the absence (apo) or presence of combinations of ligands and peptides** (n = 40; see **table S1**). Spectra display the same region shown in **Fig. 1B**, focusing on the G258 NMR peak (location shown in **Fig. 1A**) highlighted with thick contour lines; nearby cross-peaks corresponding to other residues are shown with thin lines.

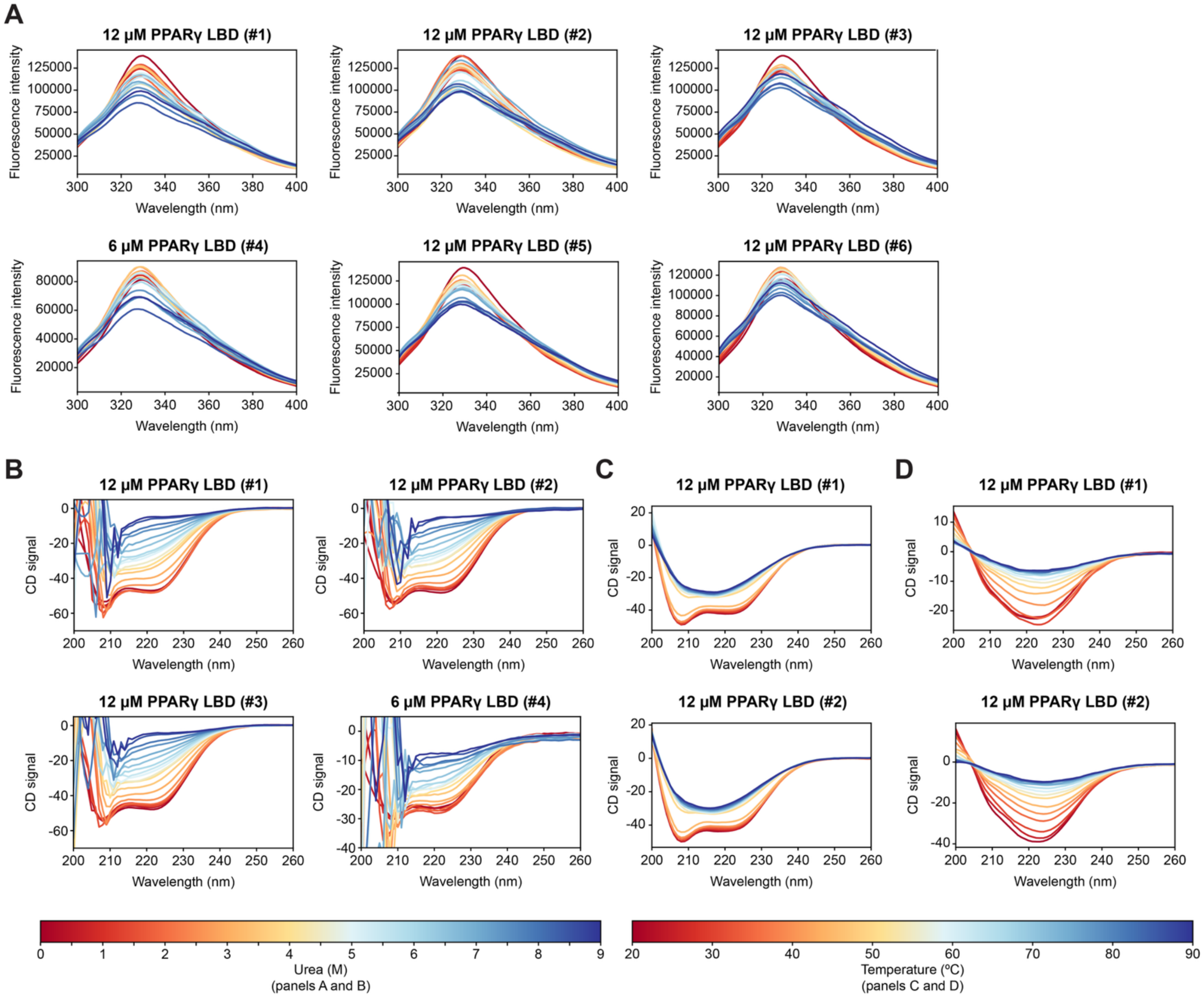



**Fig. S3. Unfolding profiles of native and refolded PPARγ LBD.** (**A, B**) Urea-induced unfolding monitored by (**A**) fluorescence at 280 nm and (**B**) circular dichroism (CD) spectroscopy. (**C, D**) Temperature-induced unfolding of (**C**) native and (**D**) refolded PPARγ LBD. The refolded protein exhibits amyloid-like CD spectra characteristic of β-sheet-rich structures. Color legends at the bottom indicate the schemes used for urea-induced (left) and temperature-induced (right) unfolding. Related to **Fig. 1, C and D**.

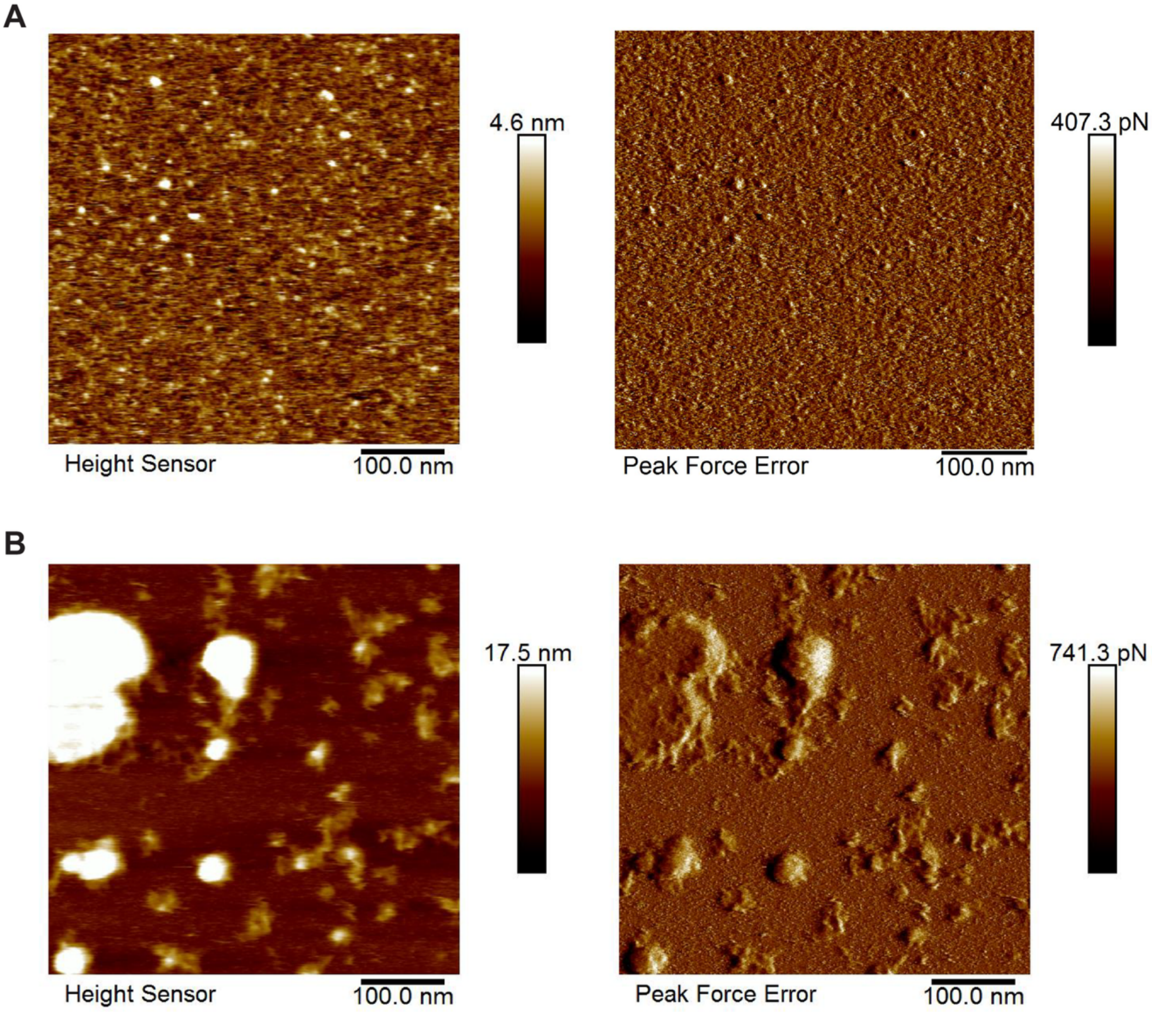


**Fig. S4. Atomic force microscopy (AFM) captures off-pathway aggregation during PPARγ LBD refolding.** Representative AFM images of (**A**) native folded PPARγ LBD and (**B**) PPARγ LBD following urea-induced unfolding and subsequent refolding via dialysis.

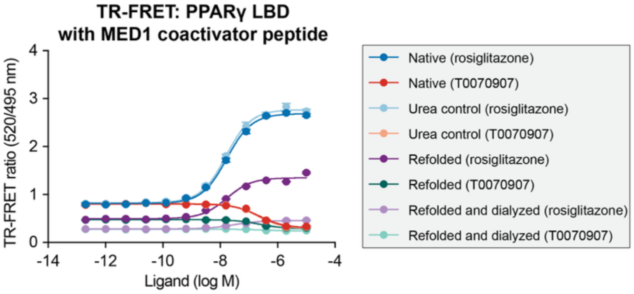


**Fig. S5. Functional recovery of PPARγ LBD is greater upon refolding at low protein concentrations.** TR-FRET assays monitoring ligand-dependent interactions between 6×His-tagged PPARγ LBD and a FITC-labeled MED1/TRAP220 coactivator peptide in response to the agonist rosiglitazone and the covalent inverse agonist T0070907. PPARγ LBD was refolded either by direct dilution into the TR-FRET master mix at 4 nM (labeled *Refolded*) or by dialysis from a substantially higher starting protein concentration of 24 μM (labeled *Refolded and dialyzed*). Both refolded preparations were assayed at matched nominal protein concentrations (4 nM) and compared with native protein in the absence (*Native*) and presence (*Urea control*) of 8 mM urea. Protein refolded directly at 4 nM exhibited greater functional recovery than protein refolded by dialysis, although neither preparation fully recovered the native response, suggesting that concentration-dependent aggregation may limit functional recovery during refolding. Data are presented as mean ± s.d. (n = 3 technical replicates) from one of two independent experiments and fitted to a three-parameter sigmoidal dose-response equation

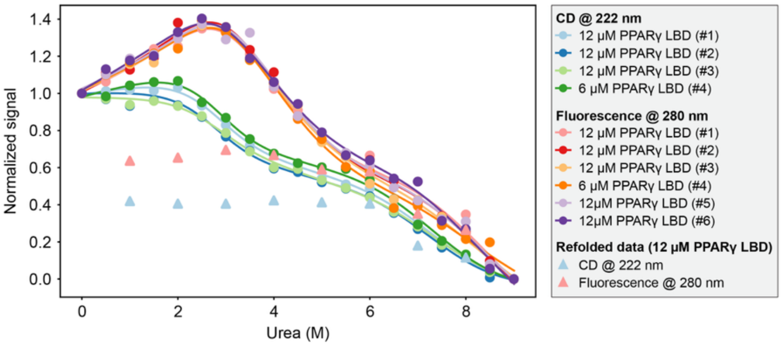


**Fig. S6. Individual fits of circular dichroism (CD) at 222 nm (n=4) and intrinsic tyrosine fluorescence at 280 nm (n=6) obtained from global fitting of the apo-PPARγ LBD unfolding data to a four-state model.** The overall global fitting of these data is shown in **Fig. 1C**, and the 4-state unfolding species shown in **Fig. 1D**.

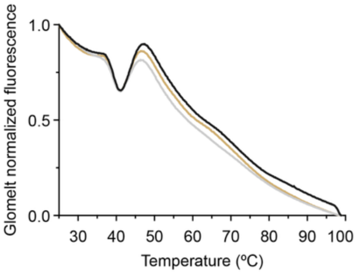


**Fig. S7.** Differential scanning fluorimetry (DSF) thermal melt of the apo-LBD reveals (n=3) high initial dye fluorescence that is quenched with increasing temperatures, indicative of exposed hydrophobic regions and heterogenous intermediates.

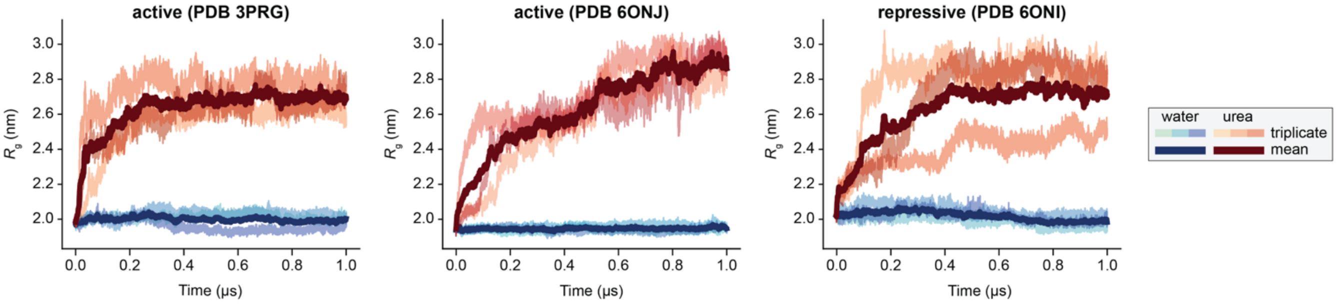


**Fig. S8.** Radius of gyration ($R_g$) values of all-atom cMD trajectories in 8 M urea relative to explicit water controls. Related to **Fig. 2A**.

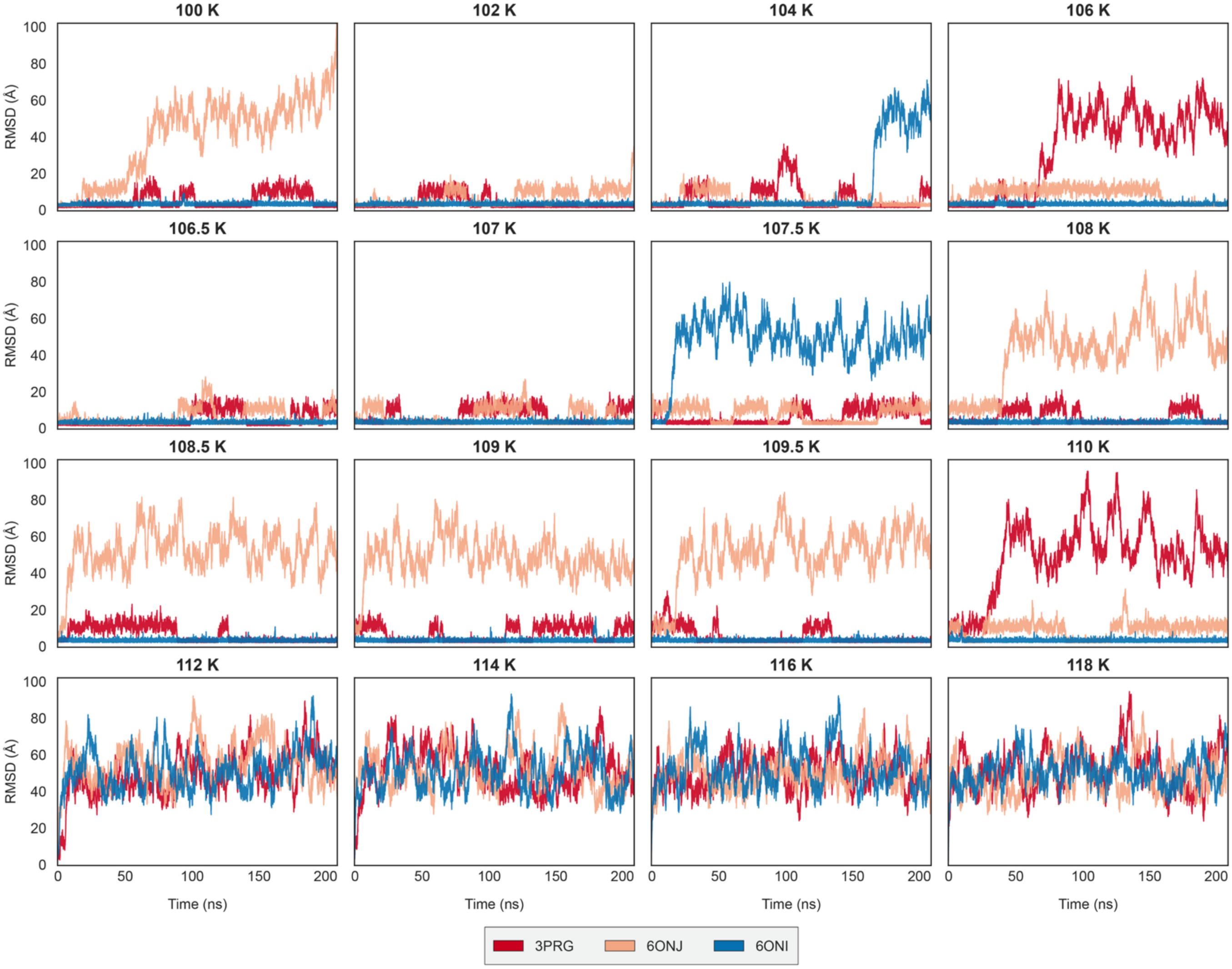


**Fig. S9. RMSD profiles of the apo-PPARγ LBD from SMOG T-REMD simulations.** RMSD relative to the respective starting structures for 16 temperature replicas of simulations initiated from active (PDB 3PRG and 6ONJ) and repressive (PDB 6ONI) conformations. Intermediate-like conformations (RMSD ~10–20 Å) are repeatedly sampled by the active-state models but only transiently by the repressive-state model (e.g., at 109 K between ~150 and 200 ns). Effective temperatures reflect the reduced, dimensionless energy units of the SMOG model scaled to Kelvin for simulation software input; the 100–118 K range brackets the folding transition region rather than representing physiological temperatures. Related to **Fig. 2, B to D**.

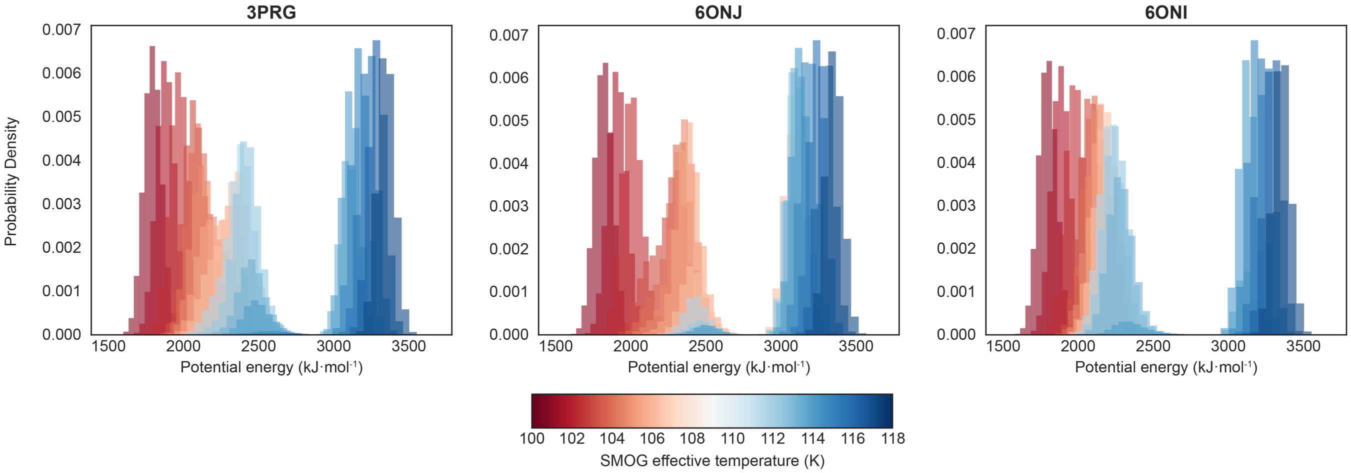


**Fig. S10. Potential-energy probability distributions of the apo-PPARγ LBD from SMOG T-REMD simulations** Simulations were initiated from active (PDB 3PRG and 6ONJ) or repressive (PDB 6ONI) starting conformations. The active-state models exhibit more distinctly separated intermediate-energy populations, whereas the repressive-state model exhibits greater overlap across the low-to-intermediate-energy range. Effective temperature reflects the reduced, dimensionless energy units of the SMOG model scaled to Kelvin for simulation software input; the 100–118 K range brackets the folding transition landscape rather than representing physiological temperatures. Related to **Fig. 2, B to D**.

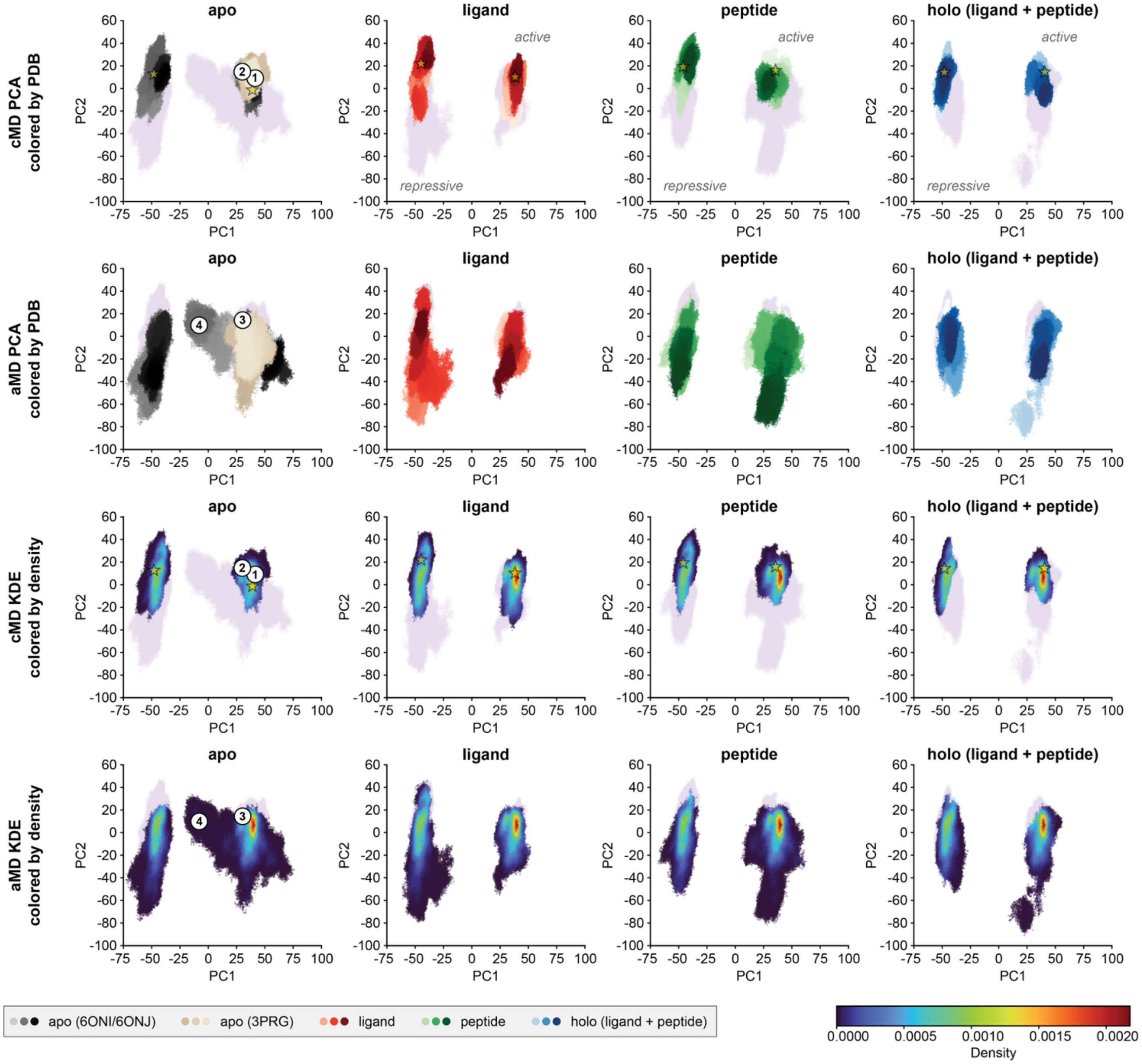



**Fig. S11. Comparison of conventional (cMD) and accelerated (aMD) molecular dynamics sampling across PPARγ LBD binding states.** cMD and aMD trajectories were projected onto the first two principal components (PC1 and PC2) calculated from Cα coordinates of the combined cMD/aMD ensemble. Simulations comprised three 1-μs trajectories per condition, initiated from active (PDB 3PRG and 6ONJ) or repressive (PDB 6ONI) conformations. Columns correspond to apo, ligand-bound, peptide-bound, and holo (ligand + peptide) conditions The top two rows show cMD and aMD projections, respectively, with different shades of each color distinguishing the three independent simulation replicates, as indicated in the legend. The bottom two rows show kernel density estimates (KDEs) of the corresponding cMD and aMD distributions. PC1 separates the active and repressive ensembles, whereas PC2 resolves conformational fluctuations within each ensemble The entire background conformational landscape is colored light purple. Stars mark starting conformations, and open circles identify the representative conformations illustrated in **Fig. 3, A and B**.

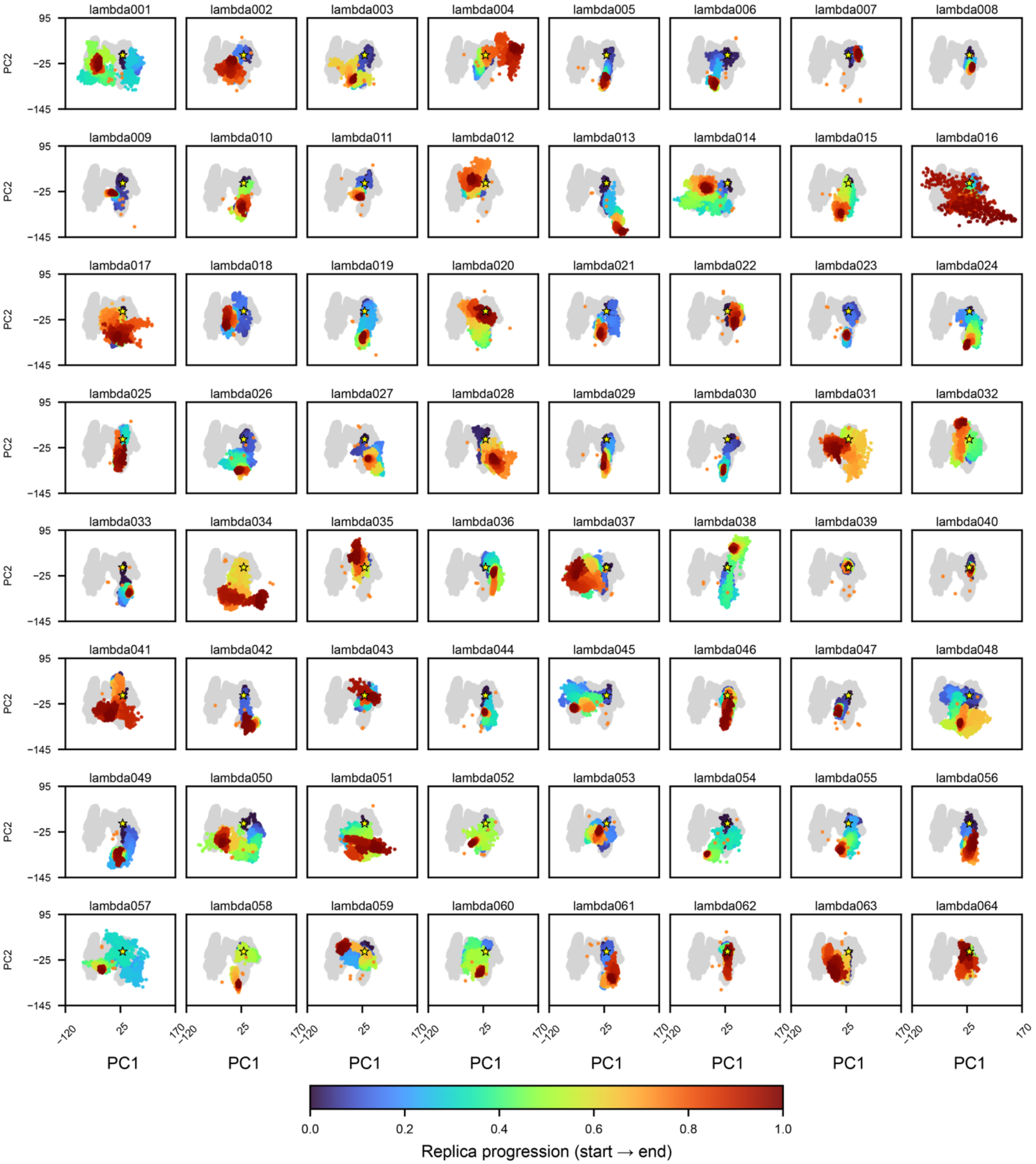


**Fig. S12. Conformational sampling of individual HREMD walkers initiated from 3PRG.** Demultiplexed trajectories of the 64 HREMD walkers projected onto the PCA landscape constructed from the combined cMD and aMD trajectories and subsampled HREMD trajectories (every 20th frame). The cMD and aMD conformational landscape is shown in gray. Individual walker projections identify trajectories crossing between the active and repressive basins along PC1. Trajectory colors indicate normalized simulation time (0 to 1). Panel numbers identify individual HREMD walkers. Stars mark the starting conformation. Related to **Fig. 4A**.

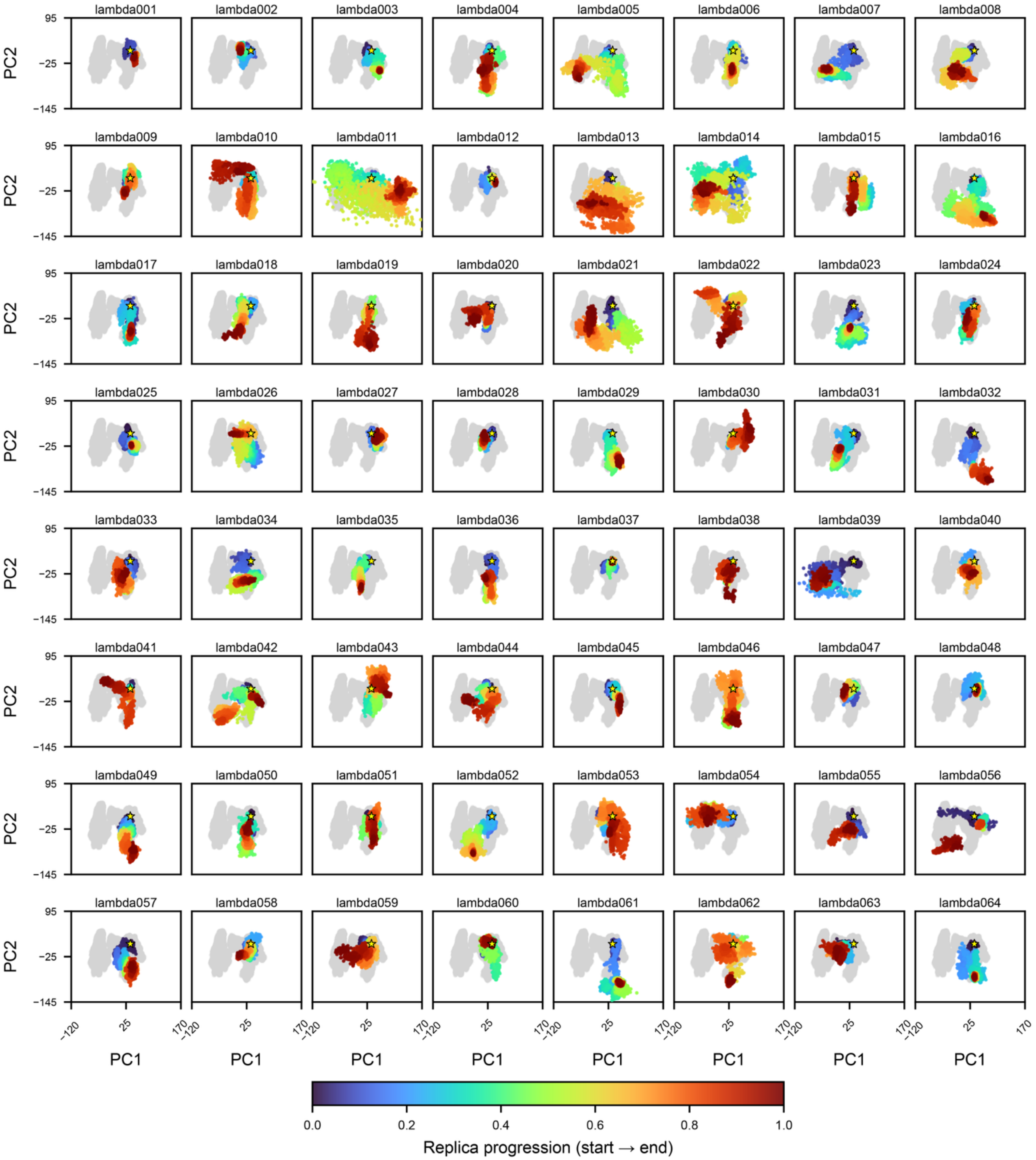



**Fig. S13. Conformational sampling of individual HREMD walkers initiated from 6ONJ.** Demultiplexed trajectories of the 64 HREMD walkers projected onto the PCA landscape constructed from the combined cMD and aMD trajectories and subsampled HREMD trajectories (every 20th frame). The cMD and aMD conformational landscape is shown in gray. Individual walker projections identify trajectories crossing between the active and repressive basins along PC1. Trajectory colors indicate normalized simulation time (0 to 1). Panel numbers identify individual HREMD walkers. Stars mark the starting conformation. Related to **Fig. 4A**.

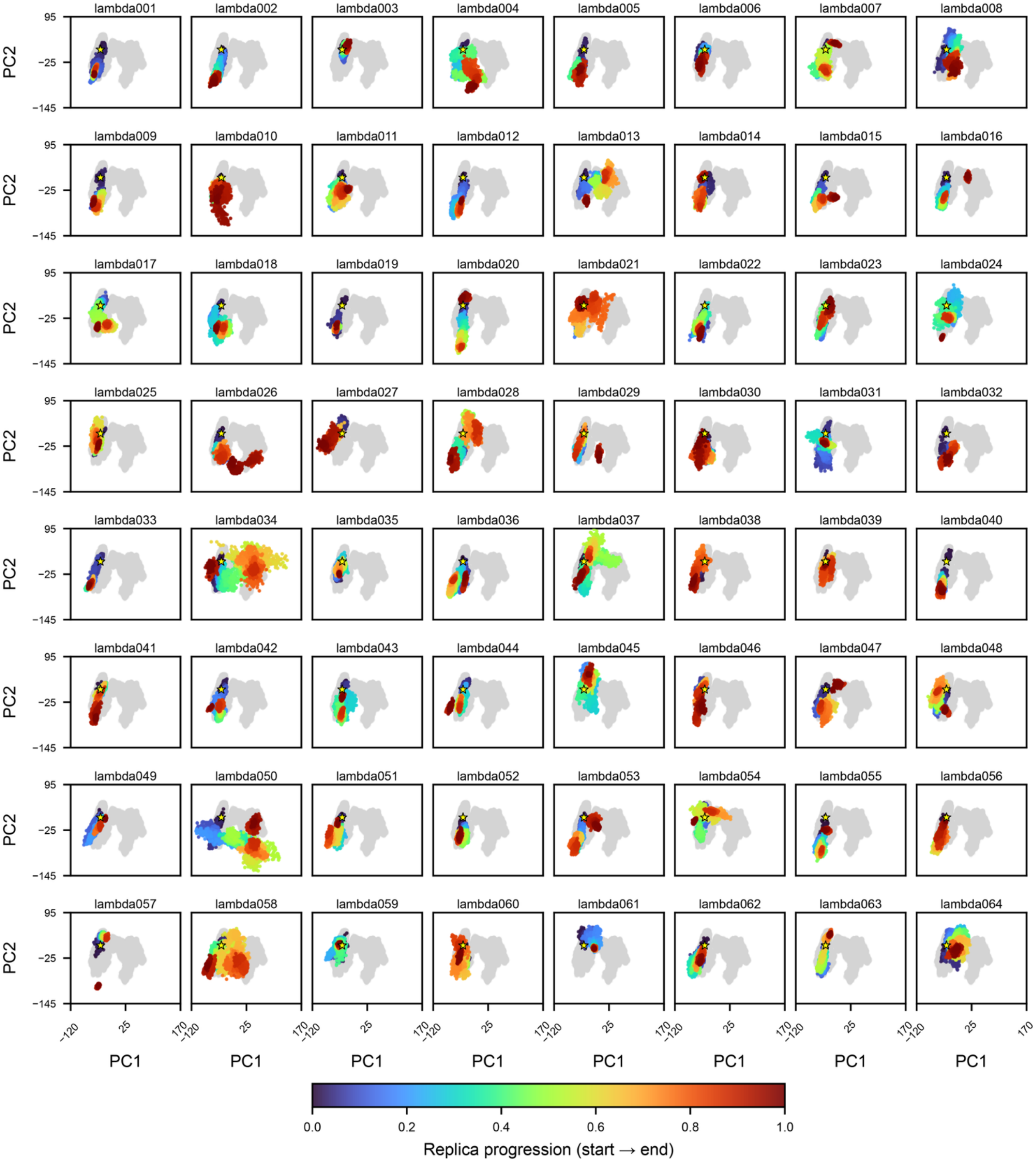


**Fig. S14. Conformational sampling of individual HREMD walkers initiated from 6ONI.** Demultiplexed trajectories of the 64 HREMD walkers projected onto the PCA landscape constructed from the combined cMD and aMD trajectories and subsampled HREMD trajectories (every 20th frame). The cMD and aMD conformational landscape is shown in gray. Individual walker projections identify trajectories crossing between the active and repressive basins along PC1. Trajectory colors indicate normalized simulation time (0 to 1). Panel numbers identify individual HREMD walkers. Stars mark the starting conformation. Related to **Fig. 4A**.

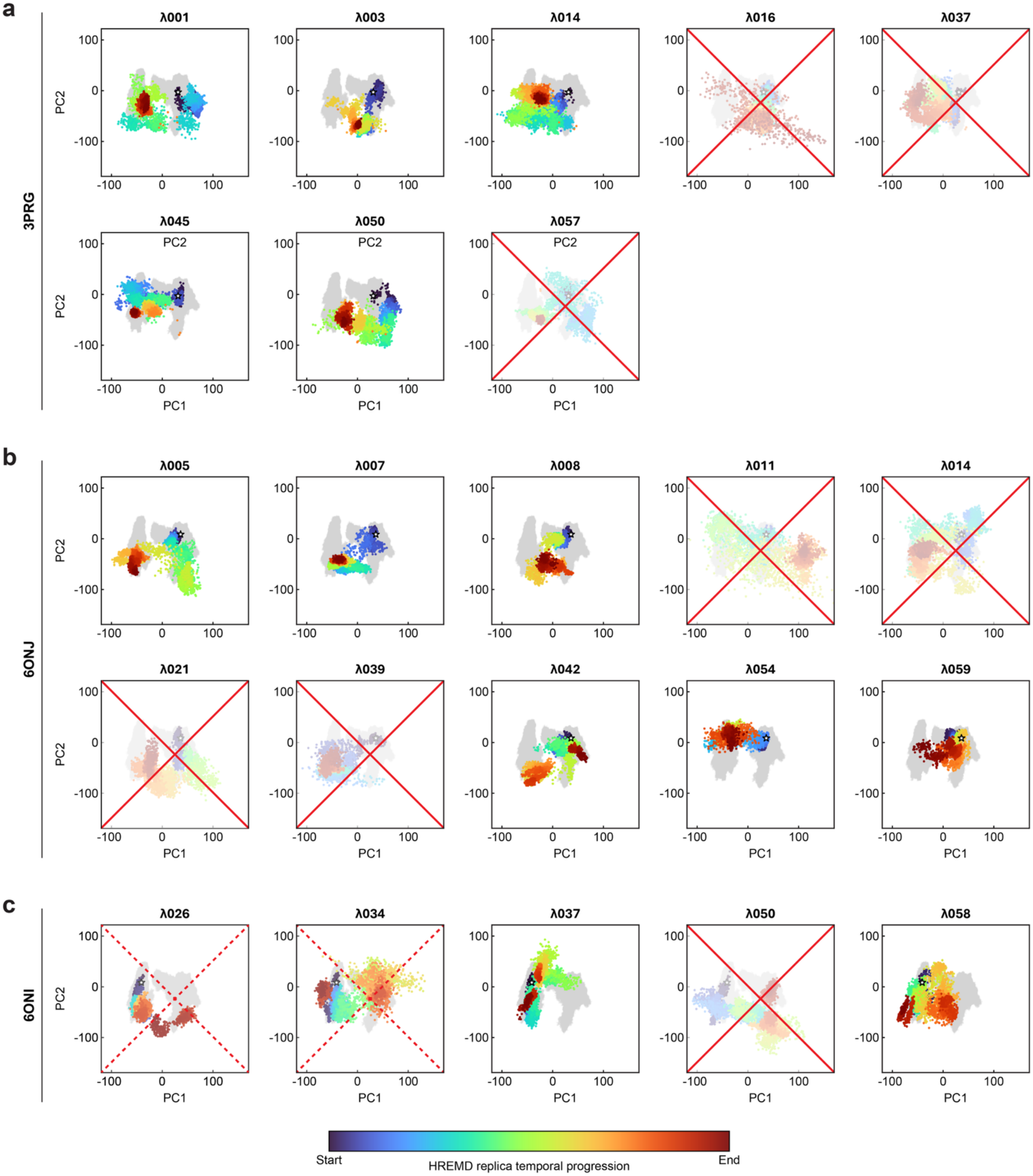


**Fig. S15. Selection of HREMD walkers for characterizing transitions between active and repressive PPARγ LBD conformations.** PCA projections of selected walkers from 64-replica HREMD simulations initiated from the active-like (**A**, PDB 3PRG), active (**B**, PDB 6ONJ), and repressive (**C**, PDB 6ONI) conformations (**figs. S12–S14**, respectively). Walkers that crossed between the active and repressive basins along PC1 were retained for TICA, MSM, and TPT analyses. Solid red crosses mark walkers excluded because they remained within one basin or sampled extensively unfolded conformations. Dashed red crosses in (**C**) mark walkers λ026 and λ034, for which frames through 95,510 and 55,990, respectively, were retained before late excursions to high RMSD. Labels above each plot identify individual walkers. Related to **Fig. 4A.**

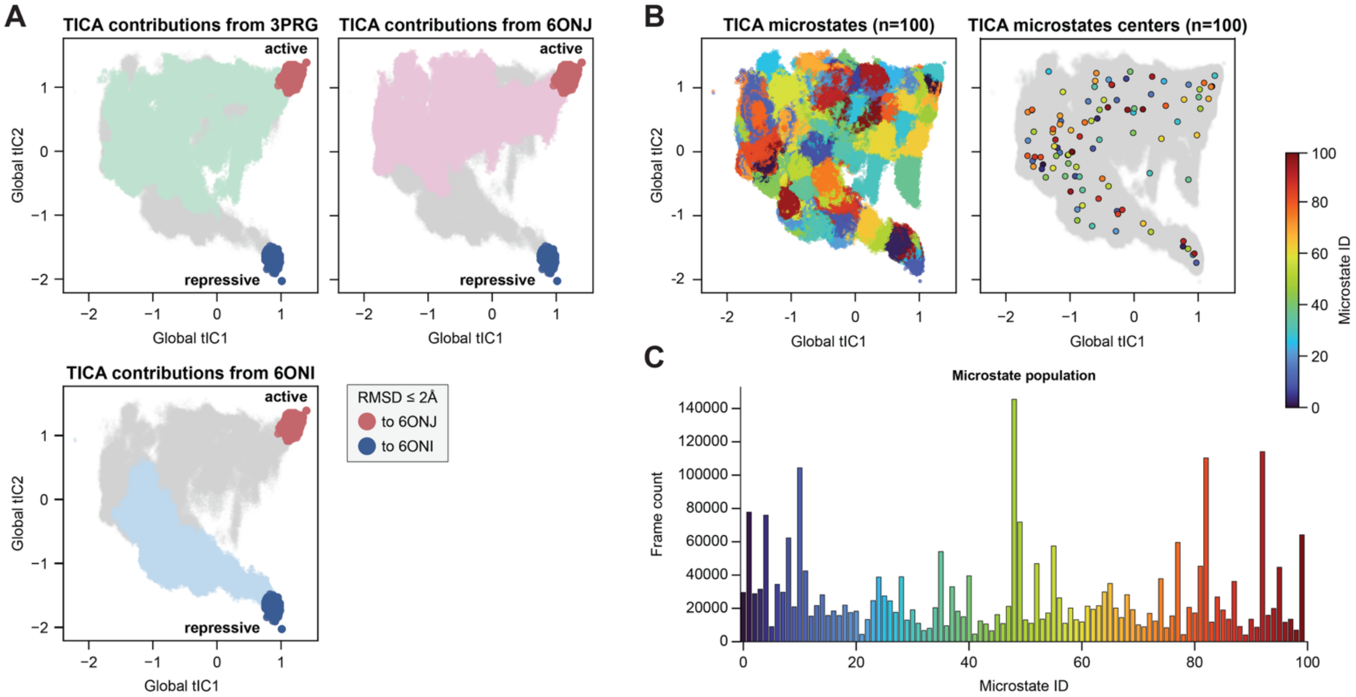


**Fig. S16. Exploratory Markov state model (MSM) microstate HREMD sampling.** (**A**) Global TICA landscape (grey) contributions of starting simulations from active (PDB 3PRG, green; PDB 6ONJ, pink) and repressive (PDB 6ONI, blue) states. Regions colored red and blue correspond to conformations within 2 Å RMSD to active (PDB 6ONJ) and repressive (PDB 6ONI) states, respectively. (**B**) Locations of 100 microstates obtained by K-means clustering of the TICA projected onto the first two TICs. The gray background in the right panel shows the sampled conformational landscape. (**C**) Number of frames in each TICA microstate. Related to **Fig. 4B**.

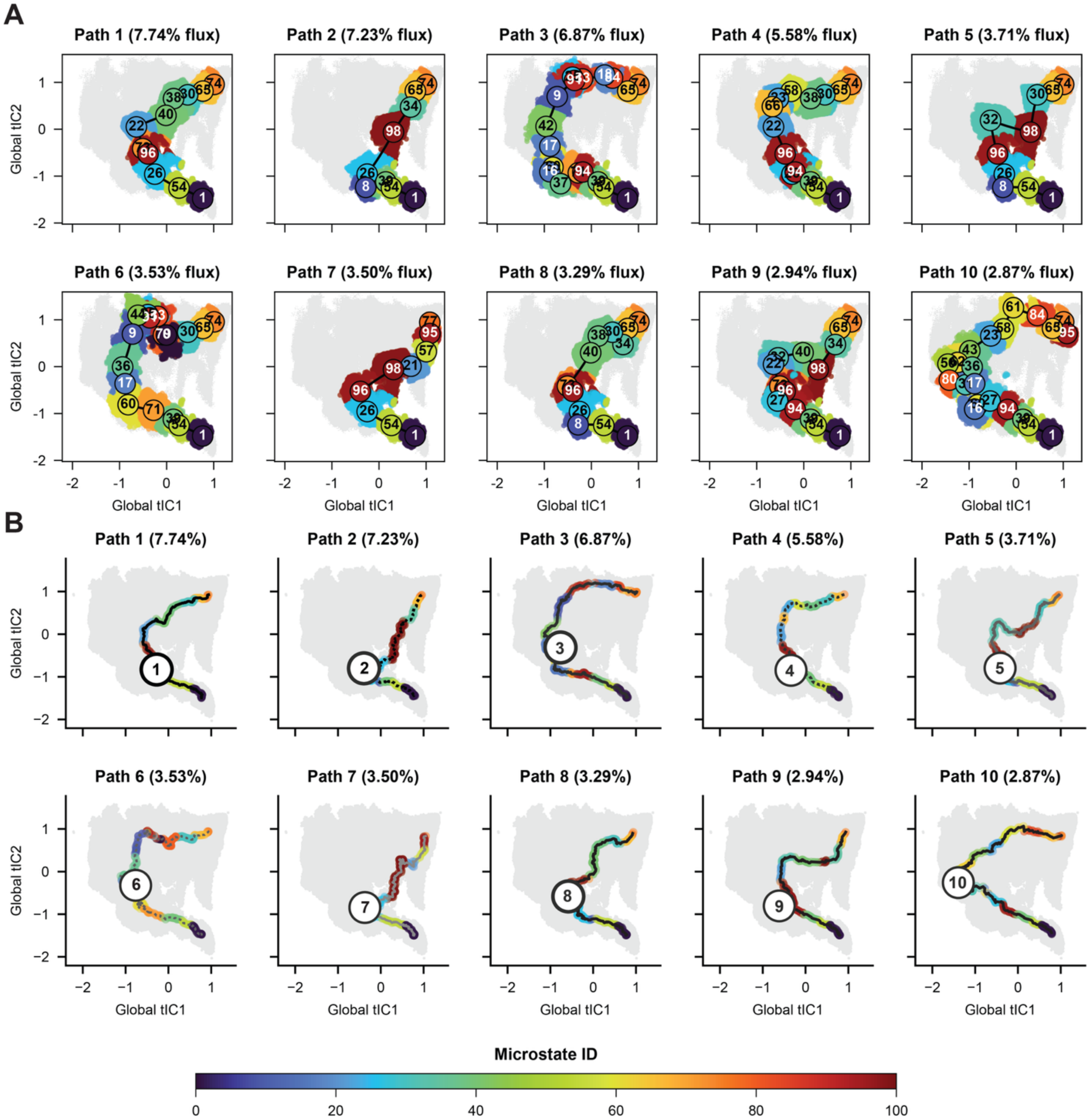


**Fig. S17. Exploratory transition path theory (TPT) analysis of HREMD simulations.** (**A, B**) Ten highest-flux transition pathways connecting the active and repressive basins identified using Dijkstra’s shortest-path analysis and displayed as (**A**) microstate connections and (**B**) individual pathway traces labeled by flux rank. The percentage of total reactive flux carried by each pathway is indicated above each plot, and colors denote microstate IDs. Related to **Fig. 4C**.

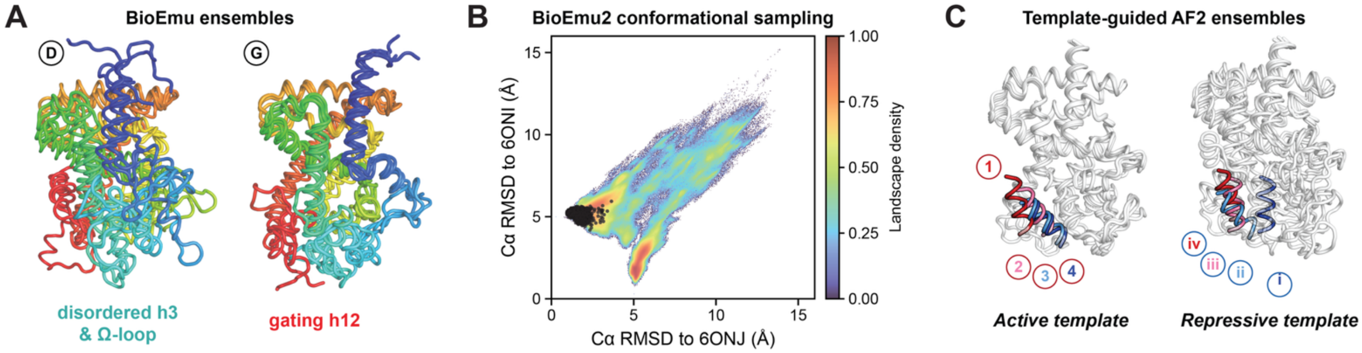



**Fig. S18. Deep-learning-generated PPARγ LBD conformations.** (**A**) Representative BioEmu v1.1-generated conformations from **Fig. 4F** showing local disorder and gating-like helix 12 rearrangements. (**B**) Projection of 10,000 BioEmu v2-generated conformations onto a two-dimensional landscape defined by Cα RMSD to active (PDB 6ONJ) and repressive (PDB 6ONI) references. (**C**) Representative intermediate conformations from iterative AF2–*ab initio* ensembles in **Fig. 4G** showing rearrangements of helices 3, 11, and 12 while retaining α-helical secondary structure. Related to **Fig. 4, F and G.**

**Cα–Cα distances (Å)**

| | 6ONJ | 6ONI | 3PRG | 1PRG A | 1PRG B |
|---|---|---|---|---|---|
| K216–K224 | 12.3 | 12.3 | 12.4 | 12.4 | 12.5 |
| K224–K232 | 13.8 | 14.3 | 13.6 | 13.9 | 13.6 |
| K224–K301 | 12.1 | 12.2 | 12.3 | 12.2 | 12.4 |
| K232–K240 | 14.8 | 9.7 | 9.5 | 12.9 | 12.0 |
| K232–K244 | 14.5 | 14.0 | 9.7 | 11.1 | 11.5 |
| K232–K265 | 18.3 | 29.4 | 26.7 | 24.3 | 22.5 |
| K244–K261 | 13.5 | 15.5 | 14.6 | 13.2 | 15.7 |
| K244–K265 | 19.4 | 20.5 | 22.8 | 21.6 | 21.1 |
| **K265–K275** | 18.6 | 23.8 | 9.6 | 13.2 | 16.2 |
| K265–K474 | 25.6 | 18.4 | 26.8 | 30.1 | 19.7 |
| K275–K457 | 18.2 | 12.1 | 16.8 | 16.2 | 16.4 |
| K275–K474 | 27.5 | 15.3 | 26.8 | 27.6 | 20.3 |
| **K301–K474** | 22.6 | 27.9 | 24.3 | 23.0 | 22.8 |
| K354–K358 | 10.5 | 9.4 | 9.0 | 9.3 | 9.3 |
| K354–K373 | 18.4 | 18.2 | 18.9 | 18.7 | 18.6 |
| K358–K458 | 12.7 | 11.4 | 13.8 | 14.8 | 13.1 |
| K367–K373 | 10.2 | 10.1 | 10.2 | 10.3 | 10.0 |
| K373–K434 | 10.4 | 10.4 | 11.0 | 11.0 | 10.8 |
| K373–K438 | 9.1 | 9.2 | 9.3 | 8.8 | 8.9 |
| K434–K438 | 6.6 | 6.5 | 6.3 | 6.9 | 6.5 |
| K457–K474 | 12.9 | 19.3 | 12.6 | 13.6 | 12.2 |

**Nζ–Nζ SASDs (Å)**

| | 6ONJ | 6ONI | 3PRG | 1PRG A | 1PRG B |
|---|---|---|---|---|---|
| K216–K224 | 18.4 | 14.7 | 27.0 | 18.1 | 9.6 |
| K224–K232 | 13.9 | 15.1 | 14.4 | 22.7 | 20.0 |
| K224–K301 | 13.5 | 14.3 | 19.1 | 14.8 | 21.2 |
| K232–K240 | 26.2 | 24.3 | 21.6 | 25.1 | 23.5 |
| K232–K244 | 23.9 | 19.0 | 5.9 | 7.3 | 5.9 |
| K232–K265 | 14.9 | 32.9 | 24.4 | 31.1 | 19.3 |
| K244–K261 | 14.1 | 16.1 | 22.1 | 20.0 | 23.9 |
| K244–K265 | 29.4 | 22.3 | 24.2 | 29.6 | 19.5 |
| **K265–K275** | 37.7 | 36.1 | 29.6 | 11.4 | 31.6 |
| K265–K474 | 36.5 | 22.9 | 29.7 | 35.1 | 24.2 |
| K275–K457 | 22.0 | 13.4 | 31.5 | 20.2 | 23.3 |
| K275–K474 | 33.0 | 23.7 | 33.2 | 29.8 | 32.9 |
| **K301–K474** | 23.9 | 43.2 | 29.6 | 25.3 | 16.6 |
| K354–K358 | 21.1 | 12.8 | 24.1 | 16.0 | 16.8 |
| K354–K373 | 15.5 | 17.7 | 13.9 | 20.6 | 17.1 |
| K358–K458 | 15.5 | 8.0 | 22.8 | 27.2 | 22.3 |
| K367–K373 | 23.3 | 23.7 | L | I | I |
| K373–K434 | 16.6 | 14.3 | 13.7 | 18.4 | 16.4 |
| K373–K438 | 6.3 | 6.8 | 8.3 | 13.0 | 4.6 |
| K434–K438 | 14.2 | 9.5 | 7.7 | 8.8 | 12.4 |
| K457–K474 | 17.8 | 36.0 | 4.5 | 13.8 | 22.1 |

**Fig. S19. Mapping of 21 previously reported apo-PPARγ LBD chemical crosslinks onto crystallographic PPARγ LBD structures.** Euclidean Cα–Cα distances (left) and Nζ–Nζ solvent-accessible surface distances (SASDs; right) for active (PDB 6ONJ), repressive (PDB 6ONI), and active-like (PDB 3PRG) conformations and two distinct conformations crystallized in PDB 1PRG (chains A and B). Green and orange cells indicate distances that satisfy or exceed the respective crosslink distance cutoffs (≤30 Å for Cα–Cα distances and ≤15 Å for SASDs). L denotes a search-limit result (Xwalk code −1; maximum search distance of 50 Å), and I denotes other unresolved SASDs (Xwalk codes −2 through −5; gray cells). Crosslinks K265–K275 and K301–K474 are highlighted in bold. Related to **Fig. 5, A and B**.

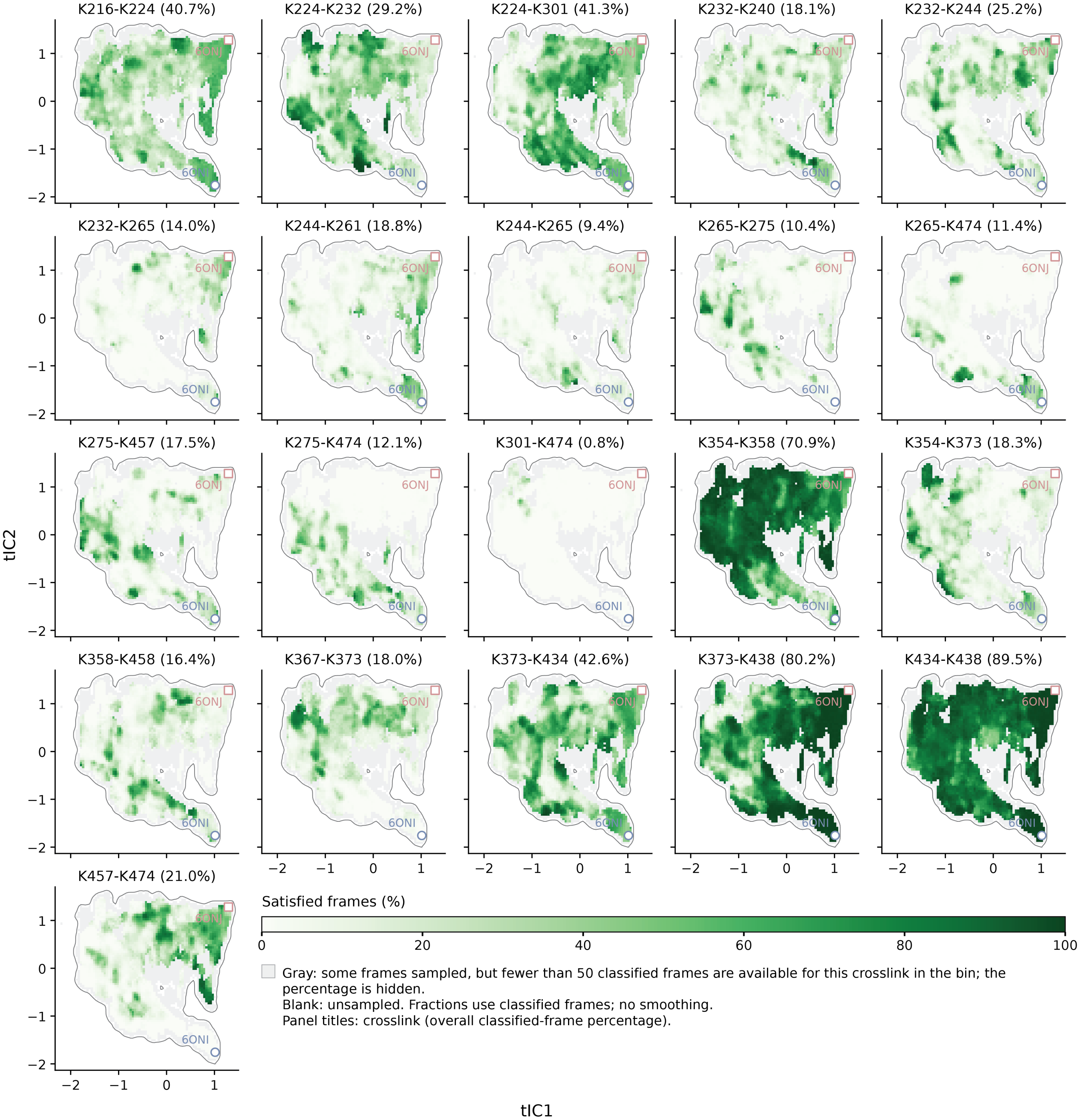


**Fig. S20. Crosslink satisfaction across the the apo PPARγ LBD cMD, aMD, and exploratory HREMD conformational landscape.** Twenty-one previously reported BS3 lysine–lysine crosslinks were evaluated across the combined cMD, aMD, and HREMD TICA landscape. Green shading indicates the percentage of classified frames within each bin satisfying the crosslink, defined by a lysine $N\zeta$–$N\zeta$ solvent-accessible surface distance (SASD) $\leq 15$ Å. Parenthesized values in panel titles give the overall percentage of classified frames satisfying each crosslink. Gray bins contain sampled frames but fewer than 50 classified frames for that crosslink; unsampled bins are blank. Markers denote active (PDB 6ONJ) and repressive (PDB 6ONI) reference positions. Related to **Fig. 5C**.

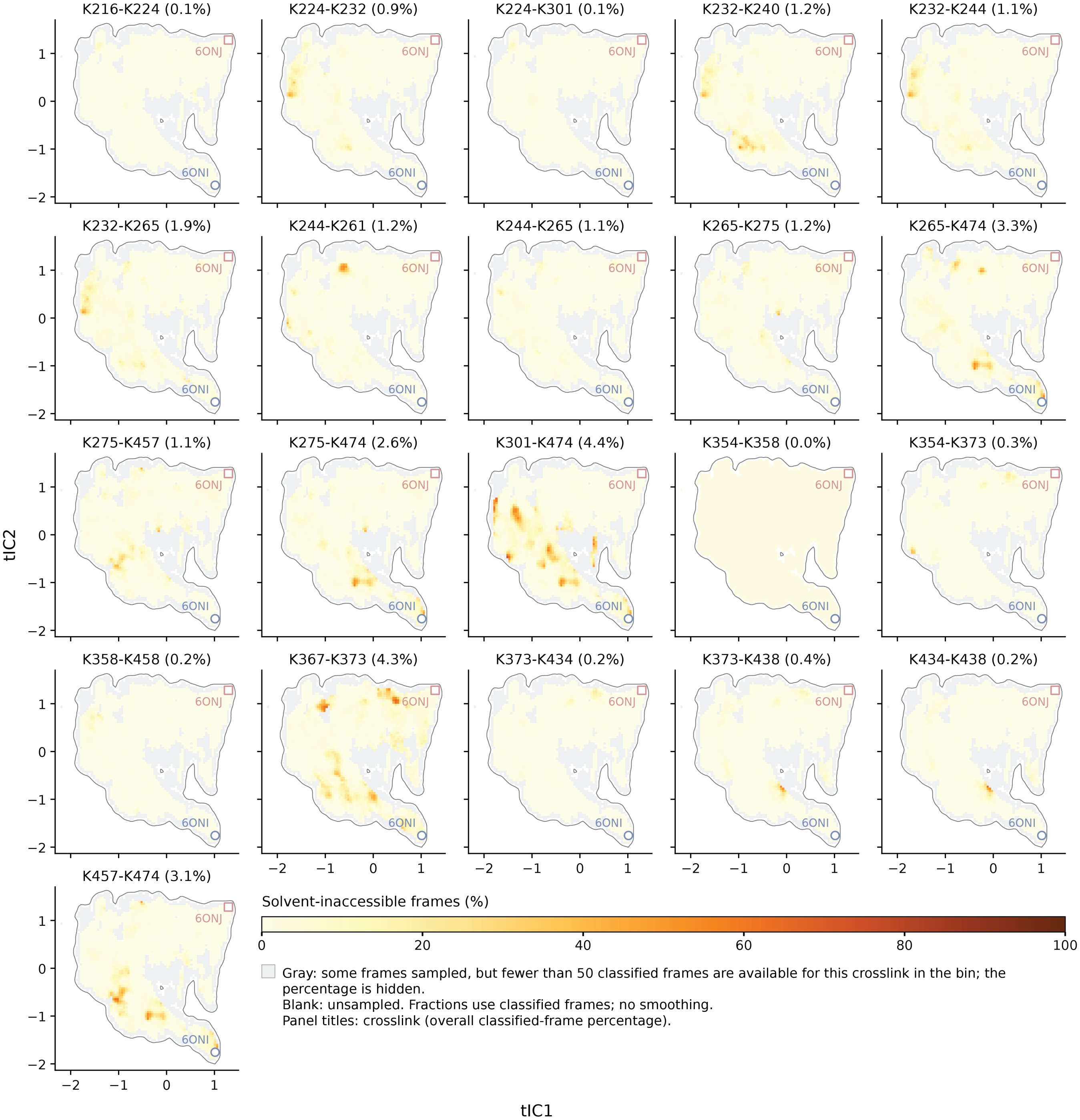


**Fig. S21. Crosslink unresolved SASDs across the apo PPARγ LBD cMD, aMD, and exploratory HREMD conformational landscape.** Twenty-one previously reported BS3 lysine–lysine crosslinks were evaluated across the combined cMD, aMD, and HREMD TICA landscape. Yellow–orange shading indicates the percentage of classified frames within each bin assigned to the solvent-inaccessible category by XWALK. Frames with finite solvent-accessible surface distances (SASDs) >15 Å are classified separately as distance violations. Parenthesized values in panel titles give the overall percentage of classified frames designated solvent inaccessible for each crosslink. Gray bins contain sampled frames but fewer than 50 classified frames for that crosslink; unsampled bins are blank. Markers denote active (PDB 6ONJ) and repressive (PDB 6ONI) reference positions. Related to **Fig. 5C**.

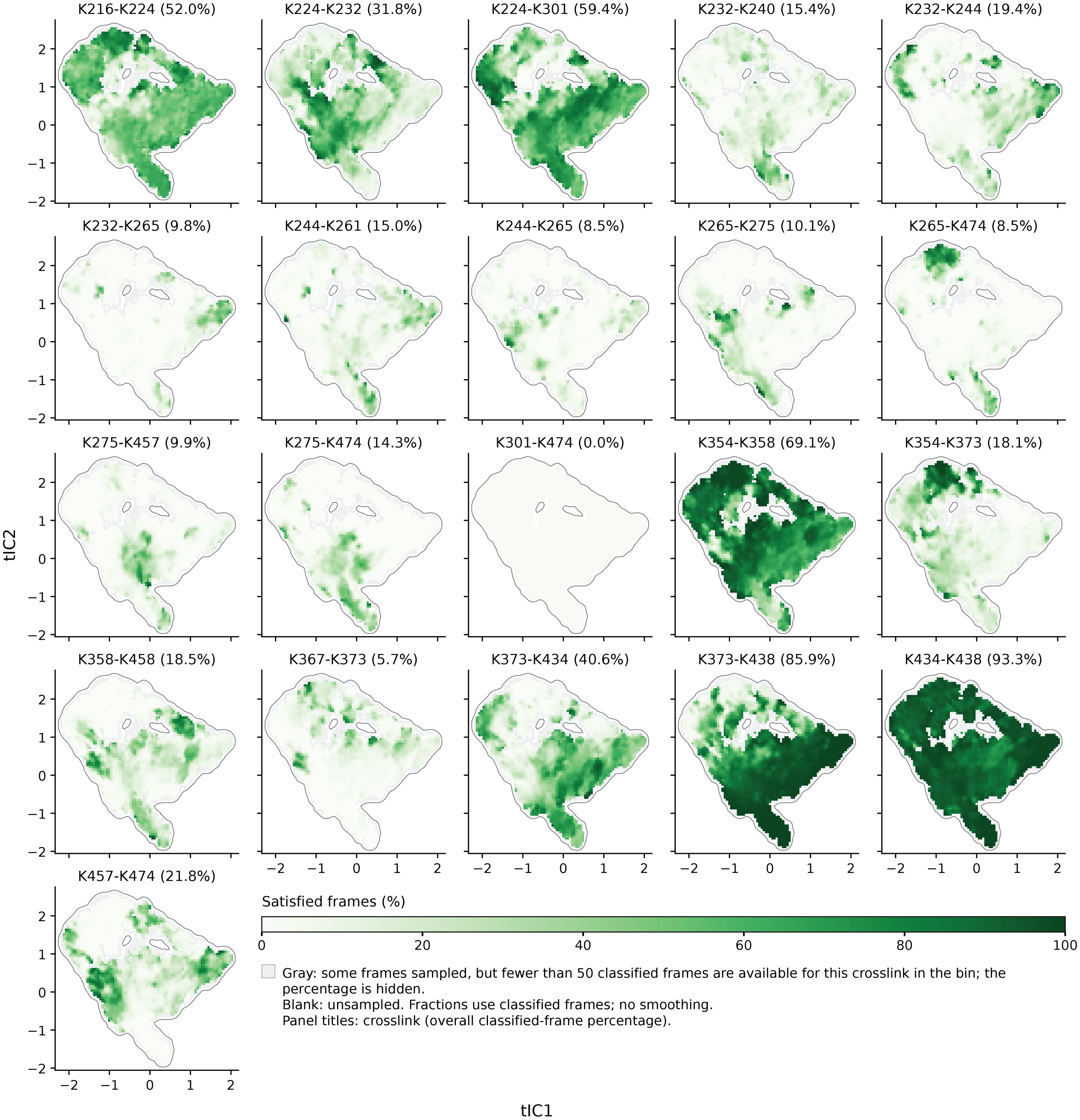


**Fig. S22. Crosslink satisfaction across the apo PPARγ LBD TPT pathway-seeded cMD conformational landscape.** Twenty-one previously reported BS3 lysine–lysine crosslinks were evaluated across the combined original and pathway-seeded cMD TICA landscape. Pathway-seeded simulations were initiated from conformations along exploratory HREMD transition path theory (TPT) pathways. Green shading indicates the percentage of classified frames within each bin satisfying the crosslink, defined by a lysine Nζ–Nζ solvent-accessible surface distance (SASD) ≤15 Å. Parenthesized values in panel titles give the overall percentage of classified frames satisfying each crosslink. Gray bins contain sampled frames but fewer than 50 classified frames for that crosslink; unsampled bins are blank. Within the pathway-seeded cMD ensemble alone, 2,567 of 12,520,000 frames (0.0205%) satisfied the ≤15 Å SASD criterion for K301–K474. Related to **Fig. 5C**.

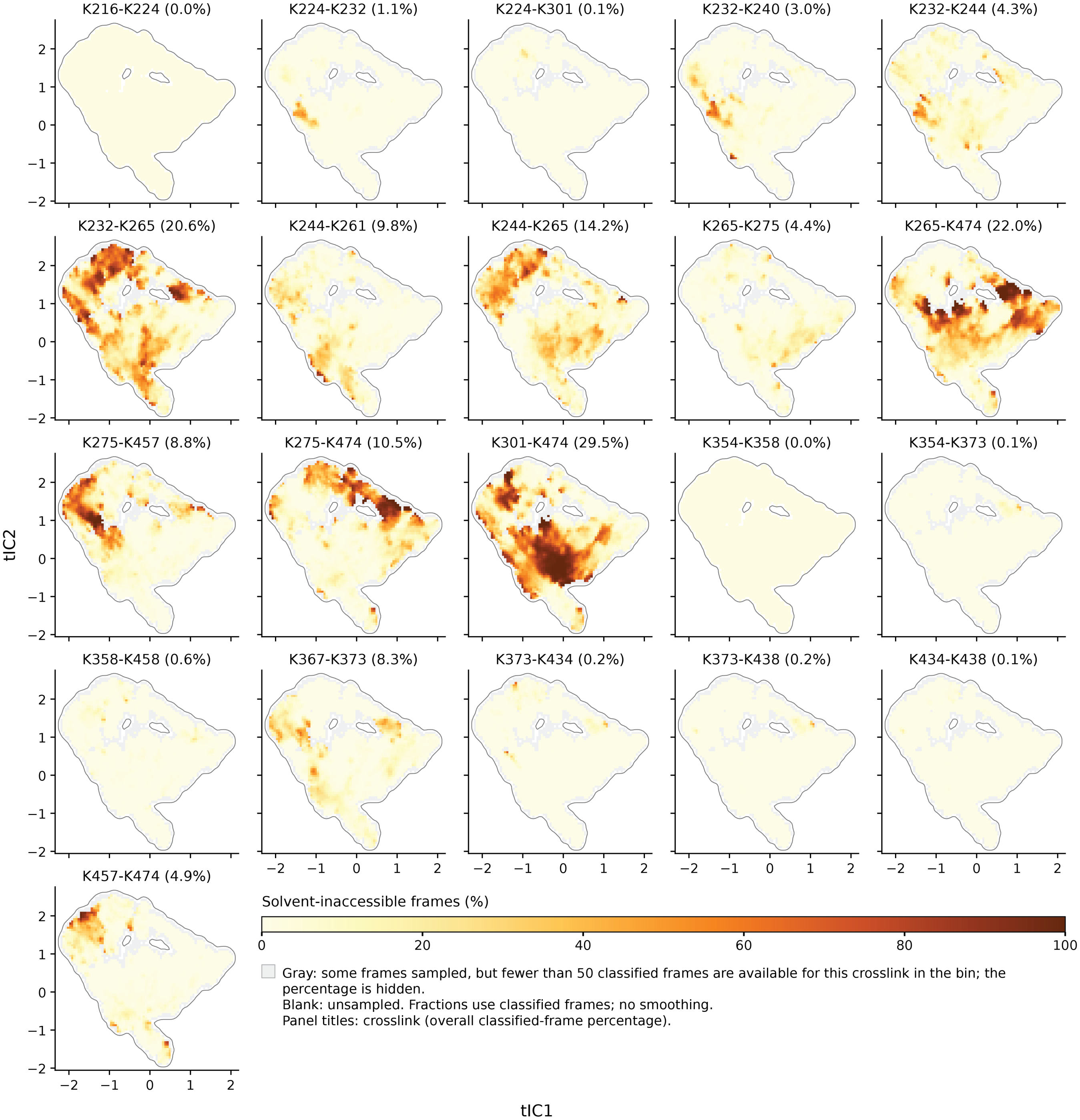


**Fig. S23. Crosslink unresolved SASDs across the apo PPARγ LBD TPT pathway-seeded cMD conformational landscape.** Twenty-one previously reported BS3 lysine–lysine crosslinks were evaluated across the combined original and pathway-seeded cMD TICA landscape. Pathway-seeded simulations were initiated from conformations along exploratory HREMD transition path theory (TPT) pathways. Yellow–orange shading indicates the percentage of classified frames within each bin assigned to the solvent-inaccessible category by XWALK. Frames with finite solvent-accessible surface distances (SASDs) >15 Å are classified separately as distance violations. Parenthesized values in panel titles give the overall percentage of classified frames designated solvent inaccessible for each crosslink. Gray bins contain sampled frames but fewer than 50 classified frames for that crosslink; unsampled bins are blank. Related to **Fig. 5C**.

**Table S1.** Conditions for forty 2D [$^{1}H$,$^{15}N$]-TROSY-HSQC spectra of $^{15}N$-labeled PPARγ LBD shown in **Fig. 1B**.

| dataset | apo or ligand | ligand pharmacology | coregulator peptide, if present |
| --- | --- | --- | --- |
| **1** | SR33065 | covalent inverse agonist | |
| **2** | SR33544 | covalent inverse agonist | |
| **3** | SR33068 | covalent inverse agonist | |
| **4** | SR32904 | covalent inverse agonist | |
| **5** | SR36706 | covalent inverse agonist | |
| **6** | T0070907 | covalent inverse agonist | |
| **7** | SR36708 | covalent inverse agonist | |
| **8** | SR36525 | covalent inverse agonist | |
| **9** | SR36668 | covalent inverse agonist | |
| **10** | SR35842 | covalent inverse agonist | |
| **11** | SR33486 | covalent inverse agonist | |
| **12** | SR32905 | covalent inverse agonist | |
| **13** | SR392694 | covalent inverse agonist | |
| **14** | ZINC5672437 | covalent inverse agonist | |
| **15** | T0070907 + CoR | covalent inverse agonist | NCoR1 corepressor peptide |
| **16** | SR33069 | covalent antagonist | |
| **17** | GW9662 + CoR | covalent antagonist | NCoR1 corepressor peptide |
| **18** | GW9662 | covalent antagonist | |
| **19** | SR33485 | covalent agonist | |
| **20** | SR36705 | covalent agonist | |
| **21** | SR401841 | covalent agonist | |
| **22** | apo | | |
| **23** | CoR | | NCoR1 corepressor peptide |
| **24** | SR33305 | covalent agonist | |
| **25** | SR10221 | inverse agonist | |
| **26** | 5-oxoETE | agonist (natural/endogenous) | |
| **27** | SR33487 | covalent agonist | |
| **28** | Oleic acid | agonist (natural/endogenous) | |
| **29** | CoA | | MED1/TRAP220 coactivator peptide |
| **30** | SR33493 | covalent agonist | |
| **31** | SR1664 | antagonist | |
| **32** | Rosiglitazone | agonist | |
| **33** | Arachidonic acid + CoA | agonist (natural/endogenous) | MED1/TRAP220 coactivator peptide |
| **34** | MRL24 | agonist | |
| **35** | T0070907 + CoA | covalent inverse agonist | MED1/TRAP220 coactivator peptide |
| **36** | Arachidonic acid | agonist (natural/endogenous) | |
| **37** | GW9662 + CoA | covalent antagonist | MED1/TRAP220 coactivator peptide |
| **38** | 15-oxoETE | agonist (natural/endogenous) | |
| **39** | Edaglitazone | agonist | |
| **40** | Edaglitazone + CoA | agonist | MED1/TRAP220 coactivator peptide |

**Table S2. Statistical comparison of three- and four-state folding models.** Global fits included the first 17 data points per replicate ($n = 170$ total data points), excluding the final two data points of each replicate. Model comparisons corrected Akaike information criterion (AICc) and Bayesian information criterion (BIC). $\Delta$ values represent the three-state minus four-state model values. Lower AICc and BIC values favor the four-state model. Related to **Fig 1, C and D**, and **fig. S6.**

| Metric | Three-state model | Four-state model | $\Delta$ (3-state − 4-state) |
| --- | --- | --- | --- |
| Global AICc | 170.89 | 122.70 | 48.19 |
| Global BIC | 266.30 | 243.80 | 22.50 |

**Movie S1.** Frames show a Dijkstra-reconstructed path 1 sequence of sampled conformations representing a candidate transition route. Playback illustrates structural progression and does not represent a continuous MD trajectory or physical transition time. Related to **Figure 4C**.

**Movie S2.** Frames show a Dijkstra-reconstructed path 8 sequence of sampled conformations representing a candidate transition route. Playback illustrates structural progression and does not represent a continuous MD trajectory or physical transition time. Related to **Figure 4C**.

**Data S1.** PPARγ LBD crystallographic ensemble (368 PDB entries, 620 chains) analyzed in this study. Related to **Fig. 3, C and D**.

**Data S2.** *K*-means cluster assignments and PDB chain identifiers for 620 PPARγ LBD crystallographic chains. Related to **Fig. 3D**.

**Data S3.** Macrostate transition probabilities for the combined original and pathway-seeded cMD model. Transition probabilities between the 20 PCCA+ macrostates at a 10-ns lag time; transitions with probabilities >0.001 are displayed in **Fig. 4D**.

**Data S4.** Previously reported BS3 lysine–lysine crosslinks from Zheng et al. Structure (2018) used to assess the apo PPARγ LBD conformational landscape. Related to **Fig. 5** and **figs. S19–S23.**
